# Altered circRNA expression and regulatory networks across eight human brain regions in alcohol use disorder

**DOI:** 10.64898/2026.12.15.774260

**Authors:** Aravind Panicker, Abhishek Kumar, Abhyuday Singh Parihar, Mintao Lin, Huiping Zhang

**Author notes:** Correspondence to: Huiping Zhang, Ph.D., Department of Psychiatry and Department of Medicine (Biomedical Genetics) Boston University School of Medicine, 72 East Concord Street Boston, MA 02118-2526, USA.

## Abstract

Circular RNAs (circRNAs) are abundant in the brain and regulate neuronal and synaptic functions, but their region-specific dysregulation in alcohol use disorder (AUD) remains poorly characterized. We used ribosomal RNA-depleted RNA sequencing to profile eight reward- and motor-related brain regions from 12 individuals with AUD and 12 sex- and ancestry-matched controls of European decent. CircRNAs was quantified with DCC and analyzed with limma-voom. Using nominal *P* < 0.05 and |fold change| ≥ 2, we identified differentially expressed circRNAs in the amygdala (99), caudate nucleus (115), cerebellum (73), hippocampus (77), nucleus accumbens (83), prefrontal cortex (82), putamen (107), and ventral tegmental area (78). Host-gene pathway analyses implicated reward, stress, motor learning, and cognitive control. Integrated circRNA-miRNA-mRNA analyses identified region-specific regulatory networks and hub genes. Machine-learning models showed that circRNA signatures could distinguish AUD cases from controls. These findings map regional circRNA alterations associated with AUD and nominate regulatory candidates for follow-up.

## Introduction

Alcohol use disorder (AUD) is a chronic, relapsing condition characterized by impaired control over alcohol use and continued consumption despite adverse consequences. In 2019, an estimated 14.1 million U.S. adults (5.6% of the population aged 18 or older) met diagnostic criteria for AUD, ^1^. AUD has an estimated heritability of approximately 50%, reflecting substantial genetic contributions alongside environmental influences ^2^. Factors such as prenatal alcohol exposure, childhood adversity, psychosocial stress, and peer influences may affect AUD susceptibility through epigenetic mechanisms that alter gene expression without changing the DNA sequence ^3, 4^. Genetic and environmental influences ultimately converge on brain structure and function, contributing to the development and persistence of AUD.

Chronic alcohol exposure induces neuroadaptations associated with tolerance, dependence, and withdrawal ^5^. These adaptations are accompanied by changes in gene expression across brain regions involved in reward processing, cognitive control, emotional regulation, memory, and motor function ^6, 7^. AUD is therefore understood to arise through interactions among genetic vulnerability, alcohol exposure, and progressive molecular and cellular adaptations ^8, 9^. Relevant regions include the amygdala (AMY), caudate nucleus (CN), cerebellum (CRB), hippocampus (HIP), nucleus accumbens (NAc), prefrontal cortex (PFC), putamen (PUT), and ventral tegmental area (VTA). Together, these regions contribute to reward, memory, emotion, executive function, and motor control that are disrupted in AUD ^10, 11^.

Circular RNAs (circRNAs) are covalently closed RNA molecules produced through back-splicing of precursor mRNAs. Their circular structure increases their resistance to exonucleolytic degradation relative to many linear RNAs ^12, 13^. CircRNAs are abundant in the brain and exhibit tissue-, cell-type-, and developmental-stage-specific expressions. Their localization and expression patterns have prompted investigation of their potential roles in neuronal differentiation, synaptic plasticity, and memory ^14, 15^. Proposed mechanisms include interactions with microRNAs (miRNAs) and RNA-binding proteins, as well as effects on transcription and other RNA-processing events ^16, 17^.

CircRNAs may therefore be relevant to alcohol-associated changes in gene regulation. In support of this possibility, Vornholt et al. reported interactions among circRNAs, miRNAs, and AUD-associated mRNAs in the nucleus accumbens (NAc), including a predicted relationship involving circRNA-406742 and miR-1200 ^18^. That study also reported enrichment of circRNA expression quantitative trait loci (eQTLs) among genetic variants associated with AUD and smoking. These findings suggest that circRNAs may participate in regulatory processes relevant to substance use disorders. However, circRNA dysregulation has not been systematically characterized across multiple human brain regions in AUD.

In this study, we profiled circRNA expression in eight reward- and motor-related brain regions from postmortem tissue of individuals with AUD and matched controls (Supplementary Table S1). We identified region-specific differentially expressed circRNAs and conducted functional analyses of their host genes. We also integrated circRNA, miRNA, and mRNA data to construct candidate regulatory networks, used protein-protein interaction (PPI) analyses to prioritize network hubs, and evaluated the exploratory classification potential of circRNA expression profiles using machine-learning methods. Finally, we combined evidence from these analyses to prioritize circRNA candidates for further study. These analyses provide a multi-region assessment of circRNA associations with AUD and a framework for selecting candidates for replication and experimental validation.

## Results

### Differentially expressed circRNAs across eight brain regions

Region-specific analyses identified differentially expressed circRNAs in all eight brain regions examined. Using the prespecified threshold of unadjusted *P* < 0.05 and |log_2_FC| ≥ 1, we detected 99 differentially expressed circRNAs in the amygdala (AMY), 115 in the caudate nucleus (CN), 73 in the cerebellum (CRB), 77 in the hippocampus (HIP), 83 in the nucleus accumbens (NAc), 82 in the prefrontal cortex (PFC), 107 in the putamen (PUT), and 78 in the ventral tegmental area (VTA) (Fig. 1). The direction of differential expression varied by regions. Upregulated circRNAs predominated in HIP (47 of 77; 61.0%) and NAc (47 of 83; 56.6%). Downregulated circRNAs predominated in AMY (60 of 99; 60.6%), PFC (50 of 82; 61.0%), PUT (58 of 107; 54.2%), and VTA (60 of 78; 76.9%). VTA showed the greatest directional imbalance, with most differentially expressed circRNAs downregulated in AUD (Supplementary Fig. 1).

**Fig. 1.**
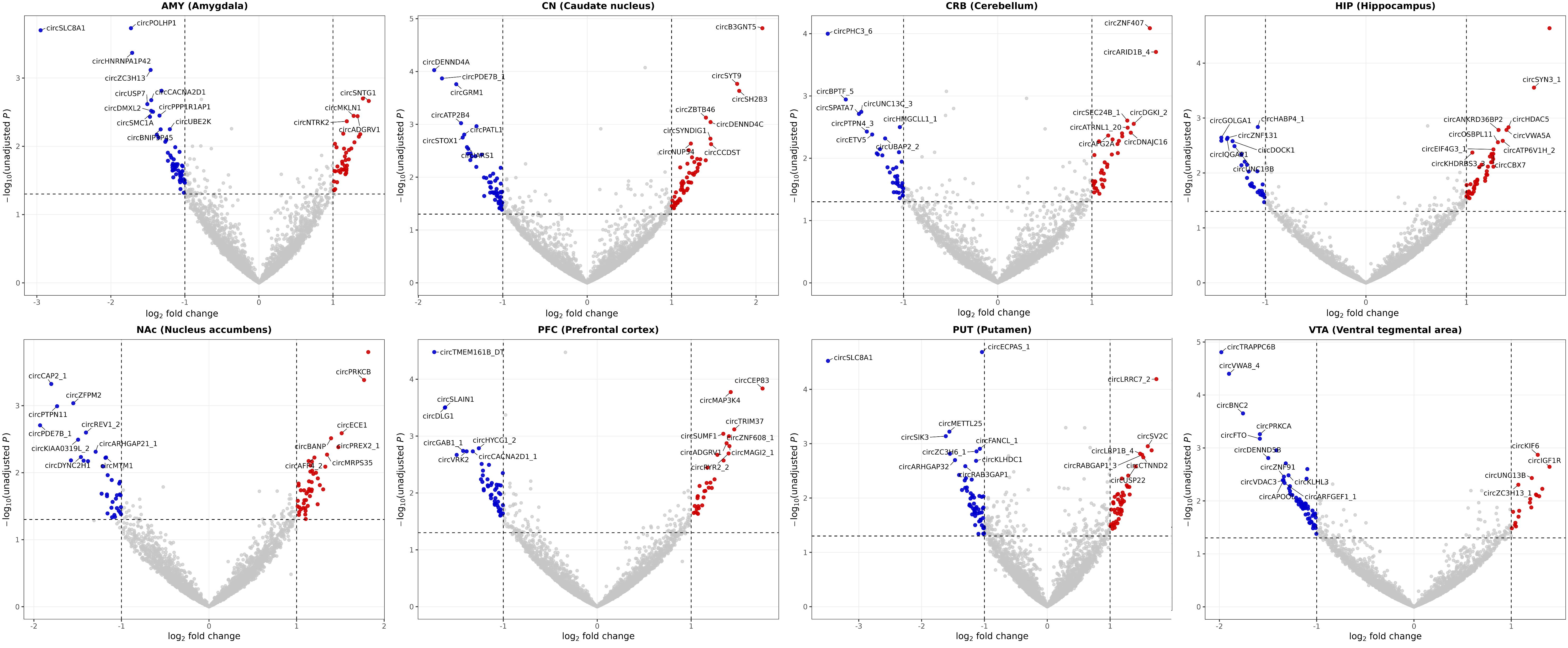
Altered circRNA expression across eight human brain regions in alcohol use disorder. Volcano plots show differential circRNA expressions in the amygdala (AMY), caudate nucleus (CN), cerebellum (CRB), hippocampus (HIP), nucleus accumbens (NAc), prefrontal cortex (PFC), putamen (PUT), and ventral tegmental area (VTA). Differential expression was assessed using region-wise limma-voom models adjusted for age, sex, RNA integrity number (RIN), and sequencing Set. Red points indicate circRNAs upregulated in AUD and blue points indicate circRNAs downregulated in AUD at unadjusted *P* < 0.05 and |log_2_FC| ≥ 1. Gray points represent circRNAs not meeting both thresholds. The 15 most significant circRNAs in each region are labeled using unique circRNA names.

Four circRNAs remained significant after Benjamini-Hochberg correction (FDR < 0.05): circB3GNT5 in CN, circECPAS_1 and circSLC8A1 in PUT, and circTRAPPC6B in VTA. Among these, circSLC8A1 showed pronounced downregulation in PUT (log_2_FC = -3.49, FDR = 0.048). Most other associations met only the nominal significance threshold. The 15 highest-ranked differentially expressed circRNAs in each region are listed in Supplementary Table S2.

Across the eight regions, 636 unique circRNAs met the prespecified differential expression threshold (*P*_unadjusted_ < 0.05 & |log_2_FC| ≥ 1). Of these, 568 (89.3%) were identified in only one region and 68 (10.7%) in two or more regions. Fifty-nine of the shared circRNAs were identified in two regions, eight in three regions, and only one (i.e., circTFAP4) in four regions (AMY, CRB, PUT, and VTA). Of the 68 circRNAs shared across regions, 49 (72.1%) exhibited consistent directional changes, while 19 (27.9%) showed region-dependent patterns (Fig. 2).

**Fig. 2.**
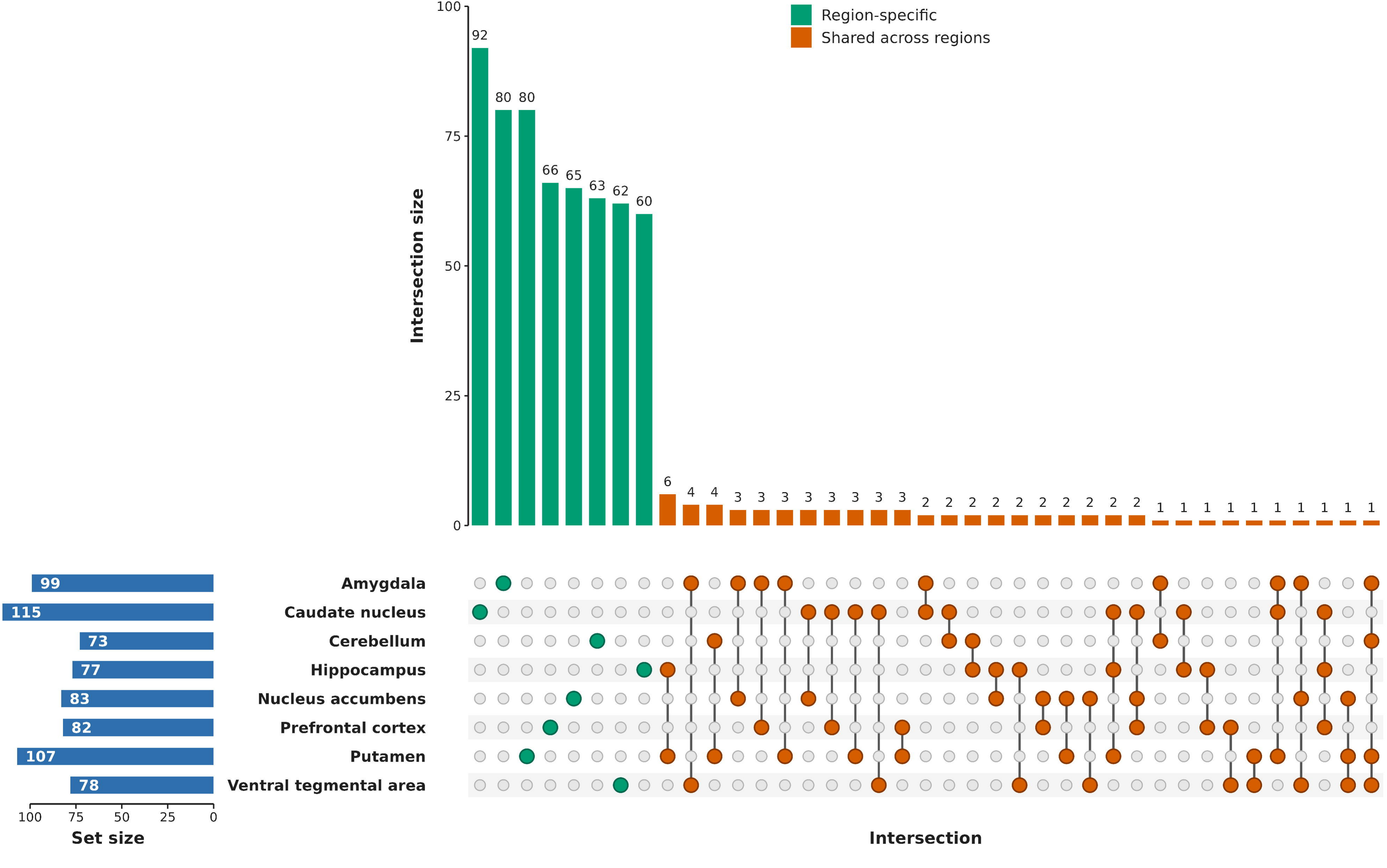
Cross-region overlap of differentially expressed circRNAs in alcohol use disorder. The UpSet plot summarizes differentially expressed (DE) circRNAs identified in each of eight brain regions and their overlap across regions. DE circRNAs were defined using an unadjusted *P* < 0.05 and |log_2_FC| ≥ 1. Horizontal bars show the total number of DE circRNAs in each region, and vertical bars show the number of circRNAs in each exact intersection. Teal bars and dots indicate region-specific circRNAs; orange bars and dots indicate circRNAs shared by two or more regions. Connecting lines identify the regions included in each shared intersection. Of the 636 unique DE circRNAs, 568 were region-specific and 68 were shared across at least two brain regions.

Together, these results indicate that AUD-associated circRNA expression patterns varied substantially across regions, with relatively few circRNAs shared among regions.

### Functional enrichment of circRNA host genes

Host-gene annotation mapped 4,045 (98.7%) of the 4,097 unique regionally filtered circRNAs to genes: 4,031 by genomic overlap and 14 by assignment to the nearest genes. The remaining 52 circRNAs were unmapped. After consolidating circRNAs assigned to the same host gene, 1,629-1,899 unique host genes per region were included in ranked enrichment analyses. Regional enrichment profiles revealed neuronal signalling, inflammatory responses, metabolism, and chromatin-associated processes (Fig. 3).

**Fig. 3.**
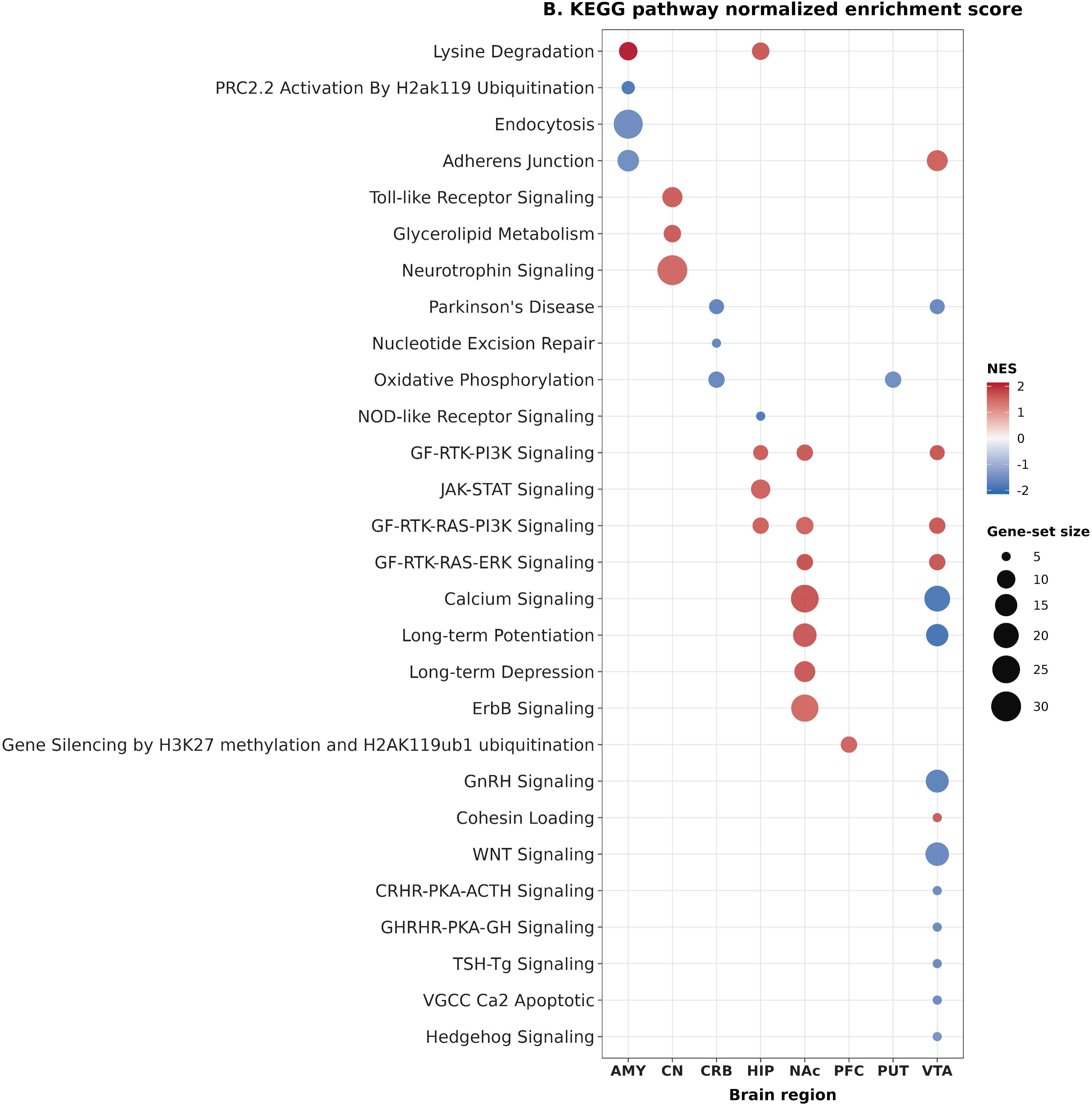
Bubble plots of KEGG pathway enrichment for host genes associated with dysregulated circRNAs across brain regions. Bubble color indicates the direction and magnitude of enrichment (red, positive normalized enrichment scores or NES; blue, negative NES), and bubble size represents gene-set size.

Three pathways reached statistical significance after FDR correction (FDR < 0.05). In AMY, *Lysine Degradation* was positively enriched (normalized enrichment score [NES] = 2.14, FDR = 0.016), whereas *PRC2.2 Activation by H2AK119 Ubiquitination* was negatively enriched (NES = -1.88, FDR = 0.038). In VTA, *Long-term Potentiation* was negatively enriched (NES = -1.95, FDR = 0.039). No other pathways met the FDR < 0.05 threshold.

Additional pathways showed nominal enrichment (*P* < 0.05) (Supplementary Table 3). In AMY, these included *Endocytosis* and *Adherens Junction*. CN showed nominal enrichment of *Toll-like Receptor Signalling*, *Neurotrophin Signalling*, and *Glycerolipid Metabolism*. In CRB, enriched gene sets included *Parkinson’s Disease*, *Oxidative Phosphorylation*, and *Nucleotide Excision Repair*. HIP showed nominal enrichment of inflammatory pathways, including *NOD-like Receptor Signalling* and *JAK-STAT Signalling*, alongside *Growth-Factor Receptor Pathways* involving *PI3K* and *RAS Signalling*. In NAc, nominally enriched pathways included *Calcium Signalling* and *Synaptic Plasticity*, including *Long-term Potentiation* and *Long-term Depression*, together with *ErbB* and *Growth-Factor Receptor Signalling*. In PFC, the nominally enriched pathways included chromatin-associated processes involving *H3K27 Methylation* and *H2AK119 Ubiquitination*. *Oxidative Phosphorylation* was also nominally enriched in PUT. VTA showed a broader set of nominally enriched pathways, including *Calcium Signalling*; *Growth-Factor Receptor*, *Neuroendocrine*, and *Developmental Pathways*; *GnRH*, *GHRHR*, and *CRHR Signalling*; *WNT* and *Hedgehog Signalling*; and *Parkinson’s Disease*-related gene sets.

Overall, enrichment patterns differed among regions. The three FDR-significant pathways, *Lysine Degradation* and *PRC2.2 Activation by H2AK119 Ubiquitination* in AMY, and *Long-term Potentiation* in VTA, provide the strongest statistical evidence in this analysis; other pathway findings are exploratory.

### Candidate circRNA-miRNA-mRNA networks

We constructed candidate circRNA-miRNA-mRNA networks by integrating sequence-based circRNA-miRNA binding predictions, miRNA-mRNA target evidence, and regional expression data. Sequence-based analyses included 590 circRNA-region associations representing 524 unique circRNAs. Annotation-supported circRNA sequences were evaluated against 2,656 mature human miRNAs. We retained circRNA-miRNA pairs supported by both miRanda and RNAhybrid and integrated these with experimentally supported or high-confidence predicted miRNA-mRNA interactions.

Across the eight regions, the candidate networks contained 190,946 regional triplet occurrences, representing 172,185 distinct triplets involving 420 circRNAs, 718 miRNAs, and 10,817 target genes. Triplet counts ranged from 17,498 in VTA to 36,483 in PUT; counts were 18,943 in AMY, 26,756 in CN, 24,351 in CRB, 25,147 in HIP, 21,199 in NAc, and 20,569 in PFC. These counts describe computationally supported candidate interactions, not experimentally measured regulatory activity.

Expression-based filtering identified a smaller subset of triplets with coordinated changes in all three RNA components. Under the stringent Tier A criterion, i.e., nominal *P* < 0.05 for circRNA, miRNA, and mRNA, with the expected competing endogenous RNA (ceRNA) directionality, 36 regional triplet occurrences were identified. A further 154 occurrences met the relaxed Tier B criterion using nominal *P* < 0.10. Tier C included 4,354 occurrences with partial expression support, and Tier D included 186,402 occurrences that retained candidate interaction evidence but did not meet the stronger coordinated-expression criteria. Tiers A and B together represented 190 (0.10%) of 190,946 occurrences, underscoring the distinction between predicted interactions and triplets with coordinated AUD-associated expression changes.

A complementary analysis that did not apply the initial two-fold circRNA-expression threshold identified 39 direction-consistent triplets at nominal *P* < 0.05. These involved 11 circRNAs, 10 miRNAs, and 33 target genes. The triplets were detected in HIP (27), PUT (7), AMY (4), and CRB (1); none met the criteria in CN, NAc, PFC, or VTA. Sixteen triplets followed the pattern of circRNA upregulation, miRNA downregulation, and mRNA upregulation; 23 showed the reverse pattern. This analysis and the Tier A analysis represent related but differently filtered subsets.

At the relaxed nominal threshold of *P* < 0.10, the complementary analysis identified 264 direction-consistent triplets. HIP again had the most (147), followed by PUT (59), AMY (45), CRB (11), and VTA (2). No complete three-RNA direction-consistent triplets were identified in CN, NAc, or PFC. These results show that the number of predicted network interactions did not correspond directly to the number of interactions supported by coordinated expression patterns.

For visualization and follow-up analyses, we prioritized five representative circRNAs per region using interaction evidence, expression-related support, and network connectivity. Their selected miRNA partners and target mRNAs were used to construct regional subnetworks (Fig. 4). These subnetworks provide focused candidate relationships for functional annotation and protein-association analyses; they do not establish direct miRNA sequestration or causal regulation.

**Fig 4.**
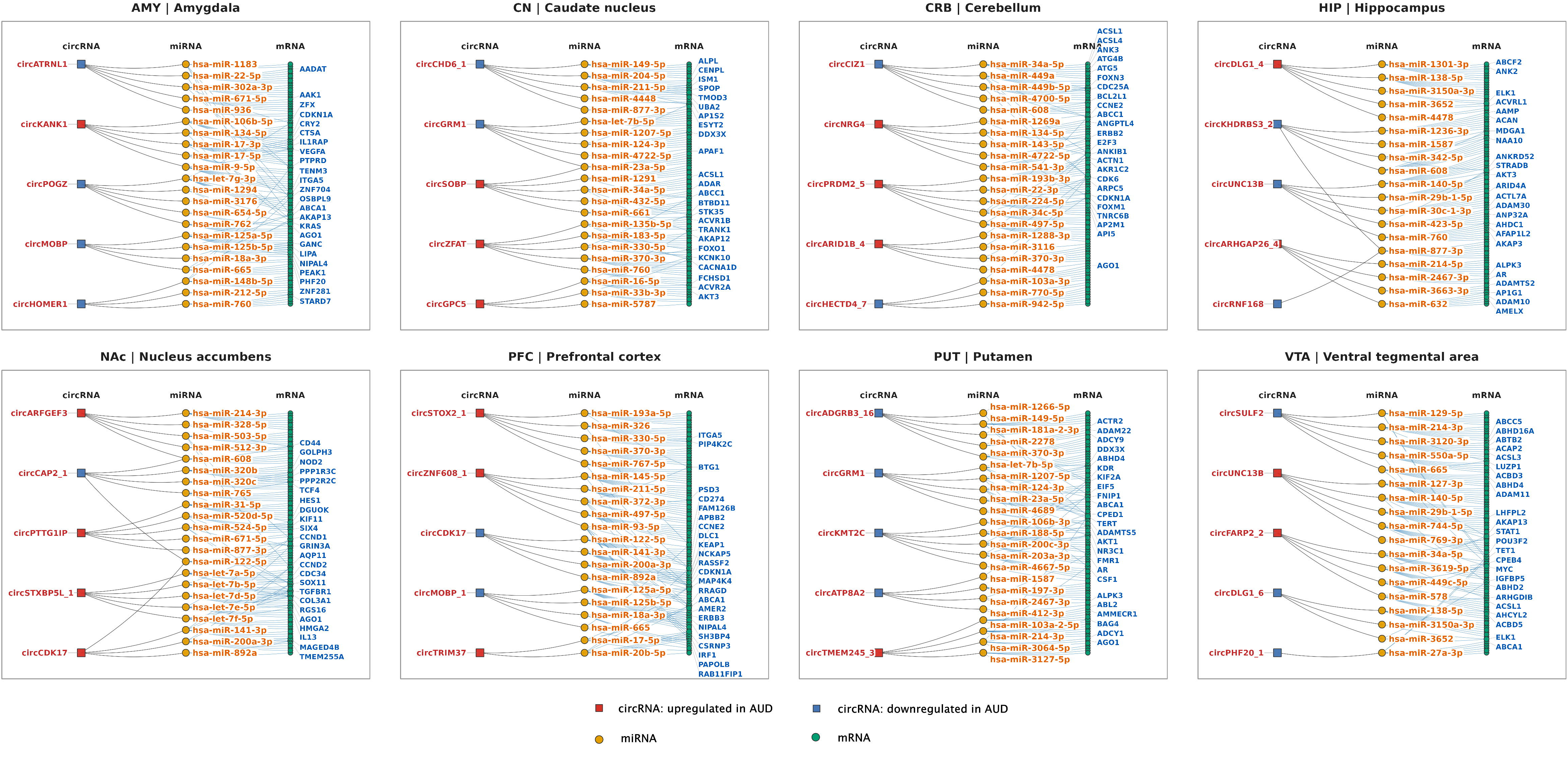
Region-specific circRNA-miRNA-mRNA regulatory subnetworks in alcohol use disorder. Representative competing endogenous RNA (ceRNA) subnetworks are shown for each of the eight brain regions. Each subnetwork includes five prioritized circRNAs per region and their associated miRNA and mRNA interactions, arranged in a three-layer structure (circRNA → miRNA → mRNA). circRNAs are represented by squares, miRNAs by orange circles, and mRNAs by green circles. Red and blue circRNA nodes indicate upregulation and downregulation in AUD, respectively. Edges denote predicted circRNA-miRNA and miRNA-mRNA regulatory relationships. CircRNAs are identified by name rather than genomic coordinates. All circRNA and miRNA nodes are labeled; for readability, only the most highly connected mRNAs are labeled in the combined figure.

### Protein-protein interaction networks and candidate hubs

We constructed protein-protein interaction (PPI) networks using the mRNA targets associated with the five prioritized circRNAs in each regional subnetwork. Regional input sets contained 101-106 target genes, of which 98.1-100% mapped to human proteins in STRING. After retaining high-confidence STRING associations (combined score ≥ 700), the networks contained 34 associations (23 proteins) in AMY, 88 associations (47 proteins) in CN, 182 associations (62 proteins) in CRB, 43 associations (33 proteins) in HIP, 134 associations (53 proteins) in NAc, 82 associations (42 proteins) in PFC, 111 associations (48 proteins) in PUT, and 43 associations (31 proteins) in VTA. Each regional protein set showed significant STRING PPI enrichment (*P* < 1.4 × 10 ). Centrality-based ranking identified ITGB1 as the leading hub in AMY, CTNNB1 in CN, MYC in CRB, CD44 in HIP, MYC in NAc, CTNNB1 in PFC, AKT1 in PUT, and MYC in VTA. Several leading hubs had relatively high connectivity: MYC had a degree of 27 in NAc and 26 in CRB; AKT1 had a degree of 23 in PUT, and CTNNB1 had a degree of 20 in CN. MYC ranked first in three regions (CRB, NAc, and VTA), and CTNNB1 ranked first in two (CN and PFC) (Supplementary Fig. 2a-h).

Comparison of the ten highest-ranked hubs per region identified 17 proteins represented in at least two regions. CTNNB1 and FOXO1 appeared in the top ten in CN, CRB, PFC, and PUT. MYC, CCND1, ERBB2, IL1B, BCL2L1, CDKN1A, and KDR appeared in three regions each. BCL2, CAV1, CD274, CDK6, COL1A1, GSK3B, ITGB1, and KRAS appeared in two regions. These recurrent proteins span multiple cellular functions, including intracellular signalling, transcriptional regulation, cell survival, and inflammatory responses.

The leading hub gene in each brain region mapped to at least one brain- or AUD-related pathway that remained significant after FDR correction. Alcohol-response pathway annotations were identified for selected hubs in the NAc and PUT: CCND1, CASP3, and BCL2L1 in the NAc, and AKT1, CTNNB1, and FOXO3 in the PUT. These pathway annotation provide functional context but do not, on their own, establish that the genes contribute to AUD-related processes.

Overall, STRING networks differed in the number and connectivity of associations across regions. The recurrence of CTNNB1, FOXO1, and MYC suggests that some region-specific candidate networks may converge on shared protein-association components. These analyses prioritize candidate hubs but do not establish their causal involvement in AUD.

### Hub-linked circRNA-miRNA-mRNA subnetworks

For each brain region, we integrated the 10 highest-ranked PPI hub genes with the corresponding circRNA-miRNA-mRNA interactions. This analysis identified 98 region-specific circRNA-miRNA-hub gene triplets, comprising 33 unique circRNAs, 56 miRNAs, and 52 hub genes. The integrated networks contained 188 nodes connected by 171 directed regulatory edges (Fig. 5). The number of triplets per region ranged from 11 to 15: AMY, 12; CN, 11; CRB, 13; HIP, 11; NAc, 13; PFC, 15; PUT, 11; and VTA, 12. All 80 region-specific hub selections (10 per region) were linked to at least one upstream circRNA-miRNA interaction.

**Fig. 5.**
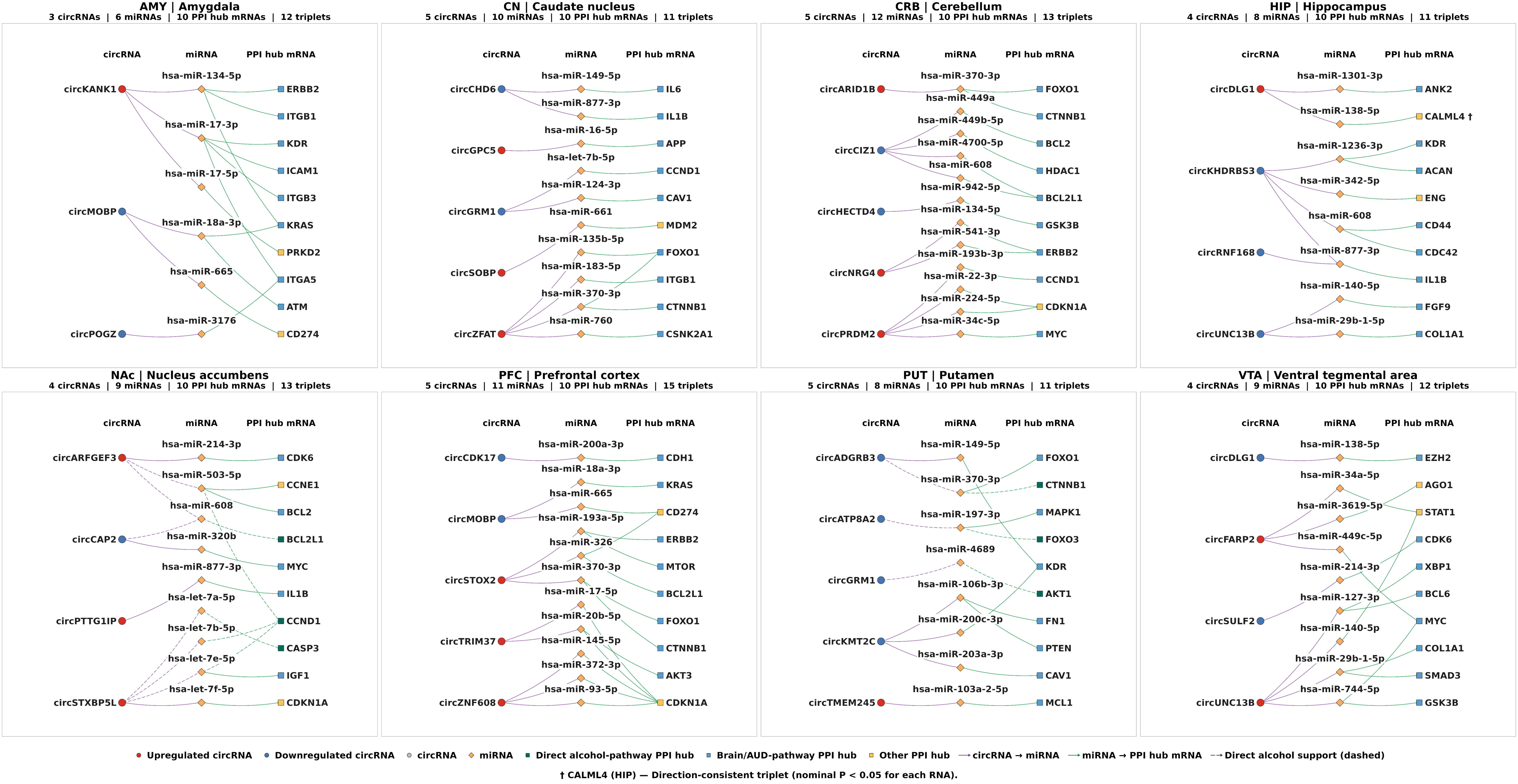
Region-specific ceRNA subnetworks linked to protein-protein interaction hubs across eight brain regions. The subnetworks connect prioritized circRNAs and miRNAs to mRNA targets corresponding to candidate hubs in region-specific, high-confidence STRING protein-protein interaction (PPI) networks. For each brain region, the top-ranked PPI hubs were mapped to their associated circRNA-miRNA-mRNA relationships. Directed edges represent predicted circRNA-miRNA and miRNA-mRNA regulatory relationships; they do not represent STRING PPI edges. The eight regional subnetworks are presented together to illustrate the region-specific convergence of ceRNA relationships with PPI hub architecture. Dashed lines highlight links in predicted circRNA–miRNA–mRNA triplets whose PPI hub gene is annotated to an alcohol-related pathway.

Several circRNAs connected to multiple hub genes in the candidate networks. In AMY, the *KANK1*-associated circRNA connected to eight hubs through three miRNAs. In HIP, the *KHDRBS3*-associated circRNA linked to six hubs, and in PFC, the *STOX2*-associated circRNA also connected to six hubs. In VTA, the *UNC13B*-associated circRNA linked to seven hubs through four miRNAs. These connection counts reflect the reconstructed computational networks and should not be interpreted as direct measures of regulatory influence.

Several hubs recurred across regional subnetworks. CTNNB1 and FOXO1 were represented in four regions, whereas MYC, CCND1, ERBB2, IL1B, CDKN1A, BCL2L1, and KDR appeared in three. CTNNB1 was connected through miR-370-3p in CN, CRB, PFC, and PUT, although the upstream circRNAs differed among regions. IL1B was linked through miR-877-3p in CN, HIP, and NAc. These repeated miRNA-hub relationships suggest possible shared downstream components within otherwise regionally distinct candidate networks.

Of the 80 regional hub selections, 68 were associated with FDR-significant brain- or AUD-related pathway annotations. Six regional hub occurrences, i.e., three in NAc and three in PUT, were linked to alcohol-response-related annotations. These included CCND1, CASP3, and BCL2L1 in NAc, and AKT1, CTNNB1, and FOXO3 in PUT. Such annotations support the relevance of selected hub genes to biological processes involved in AUD, but do not directly demonstrate that the corresponding circRNAs regulate these pathways.

Only one hub-associated ceRNA triplet in HIP, involving a DLG1-associated circRNA (chr3:197090912–197119530), hsa-miR-138-5p, and CALML4, met the stringent expression criteria (nominal *P* < 0.05 for all three RNAs) and showed consistent expression directions, with the circRNA and mRNA upregulated and the miRNA downregulated. Thus, most hub-linked subnetworks were supported by sequence-based binding predictions and miRNA-mRNA target evidence, rather than coordinated differential expression of all three RNA components. The subnetworks should therefore be interpreted as candidate regulatory architectures for future validation.

### Machine-learning classification using circRNA expression

We evaluated circRNA-based classification separately in each brain region using leave-one-out cross-validation (LOOCV). Each regional dataset included 12 individuals with AUD and 12 controls, yielding 24 held-out predictions per model. We evaluated linear support vector machine (SVM) and random forest (RF) classifiers using the top 10, 5, or 3 selected circRNAs (Top10, Top5, and Top3, respectively; Fig. 6).

**Fig. 6.**
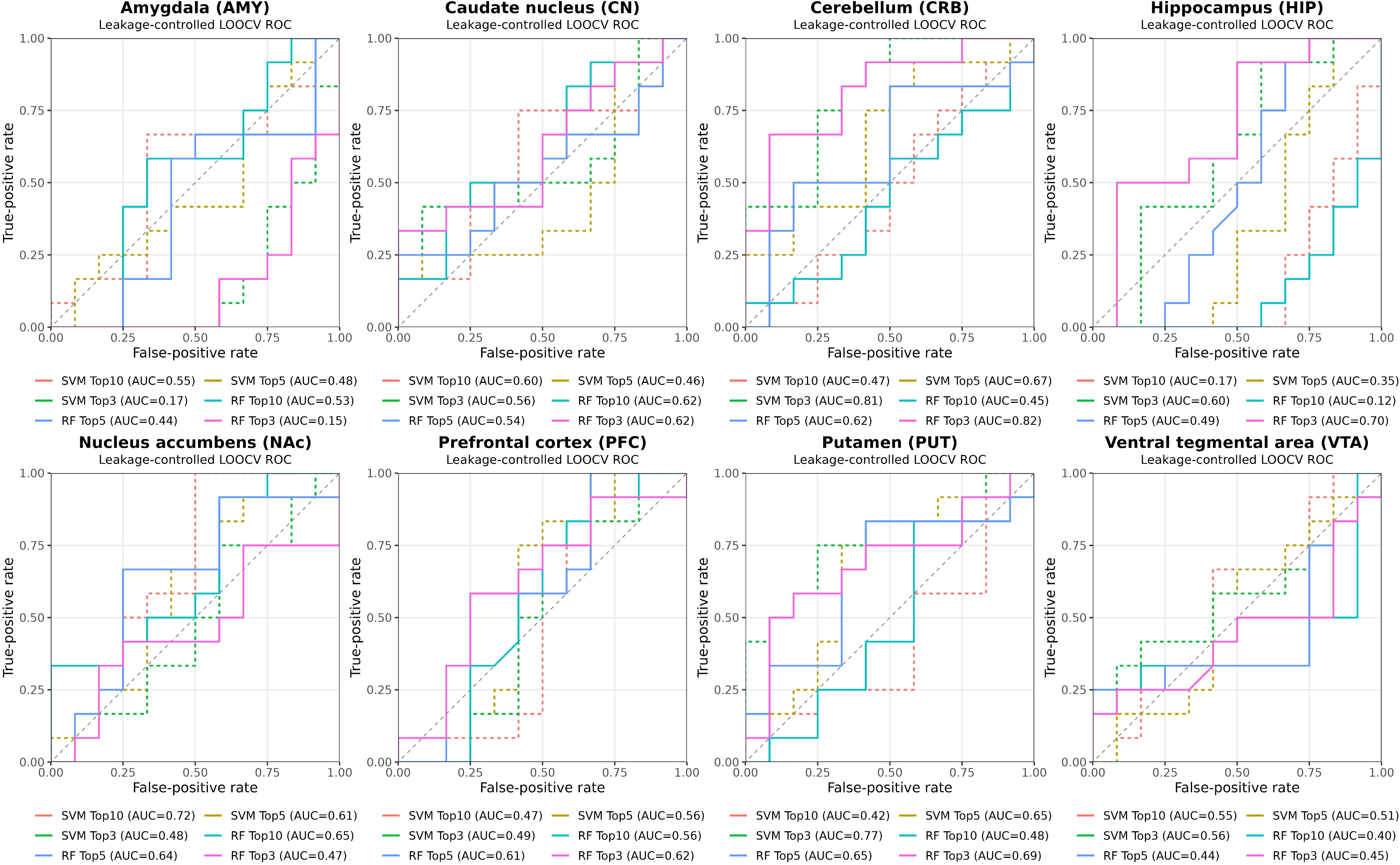
Leakage-controlled machine-learning classification of alcohol use disorder across eight brain regions. Receiver operating characteristic (ROC) curves show the leave-one-out cross-validation (LOOCV) performance of linear support vector machine (SVM) and Random Forest (RF) classifiers using the top 10, top 5, and top 3 circRNA feature sets in each brain region. Six model-feature-set combinations are presented for each region. Within each LOOCV fold, feature ranking, nuisance-covariate adjustment, scaling, and model fitting were performed using only the training samples; the held-out sample was excluded from preprocessing and feature selection. The area under the ROC curve (AUC) is reported for each model configuration. These analyses are exploratory and internally validated; performance was not assessed in an independent external cohort.

The highest observed area under the receiver operating characteristic (ROC) curve (AUC) was obtained in CRB with the Top3 RF model (AUC = 0.819; accuracy = 70.8%; sensitivity = 75.0% sensitivity; specificity = 66.7%). The Top3 SVM model in CRB had a similar AUC of 0.813 and an accuracy of 75.0%. In PUT, the Top3 SVM model achieved an AUC of 0.771, with 66.7% accuracy, 75.0% sensitivity, and 58.3% specificity.

The remaining regions exhibited lower or more variable classification performance. The highest regional AUCs were 0.722 in NAc, 0.701 in HIP, 0.625 in both CN and PFC, 0.563 in VTA, and 0.549 in AMY. Overall, discrimination was greatest in CRB and PUT, lower in NAc and HIP, and close to chance level in AMY and VTA. These estimates are exploratory given the small sample size and the absence of external validation.

The feature-set size associated with the highest observed AUC varied across regions and classifiers. Top3 models performed best in CRB, HIP, PFC, and PUT, whereas Top10 models performed best in AMY, CN, and NAc. Thus, the results do not indicate a universally optimal feature-set size or feature-selection strategy.

Feature-selection frequency also varied across models and regions. In Top10 models, 5-10 circRNAs per region were selected in at least half of LOOCV folds, compared with 2-3 circRNAs in Top3 models. Several circRNAs were selected in every Top10 fold in CRB, HIP, NAc, PFC, and PUT. In CRB, an *ARID1B*-associated circRNA was consistently selected and was also represented in the circRNA-miRNA-mRNA network and hub-linked subnetwork. This overlap supports further investigation of the circRNA but does not demonstrate biological activity.

Some circRNAs used as machine-learning features were also represented in the regional regulatory networks in CN, CRB, NAc, and PFC; no such overlap was observed in AMY, HIP, PUT, or VTA. CRB showed the greatest overlap: two Top10 circRNAs, circARID1B_4 and circPRDM2_5, appeared in the regulatory networks, including circARID1B_4, which was also selected in the Top3 model. These network annotations provide context for interpreting the features but do not independently validate classification performance.

Overall, the machine-learning results suggest exploratory, region-dependent discriminatory signals, with the highest observed AUCs in CRB and PUT. Because each regional analysis included only 24 individuals and no external validation cohort was available, these findings do not establish diagnostic or prognostic biomarker performance.

### Integrated prioritization of circRNA candidates

We integrated evidence from differential-expression analysis, circRNA-miRNA-mRNA networks, PPI hub-linked subnetworks, and the stability of machine-learning feature selection to prioritize circRNA candidates within each brain region (Fig. 7). The resulting scores are heuristic measures of relative support within the specified framework; they do not represent statistical significance or the probability of a causal effect. The top-ranked candidates were circKANK1 in AMY (score = 56.83), circGRM1 in CN (75.71), circPRDM2_5 CRB (78.86), circUNC13B in HIP (55.34), circCAP2_1 NAc (76.86), circSTOX2_1 in PFC (58.08), circECPAS_1 in PUT (56.75), and circUNC13B in VTA (59.14).

**Fig. 7.**
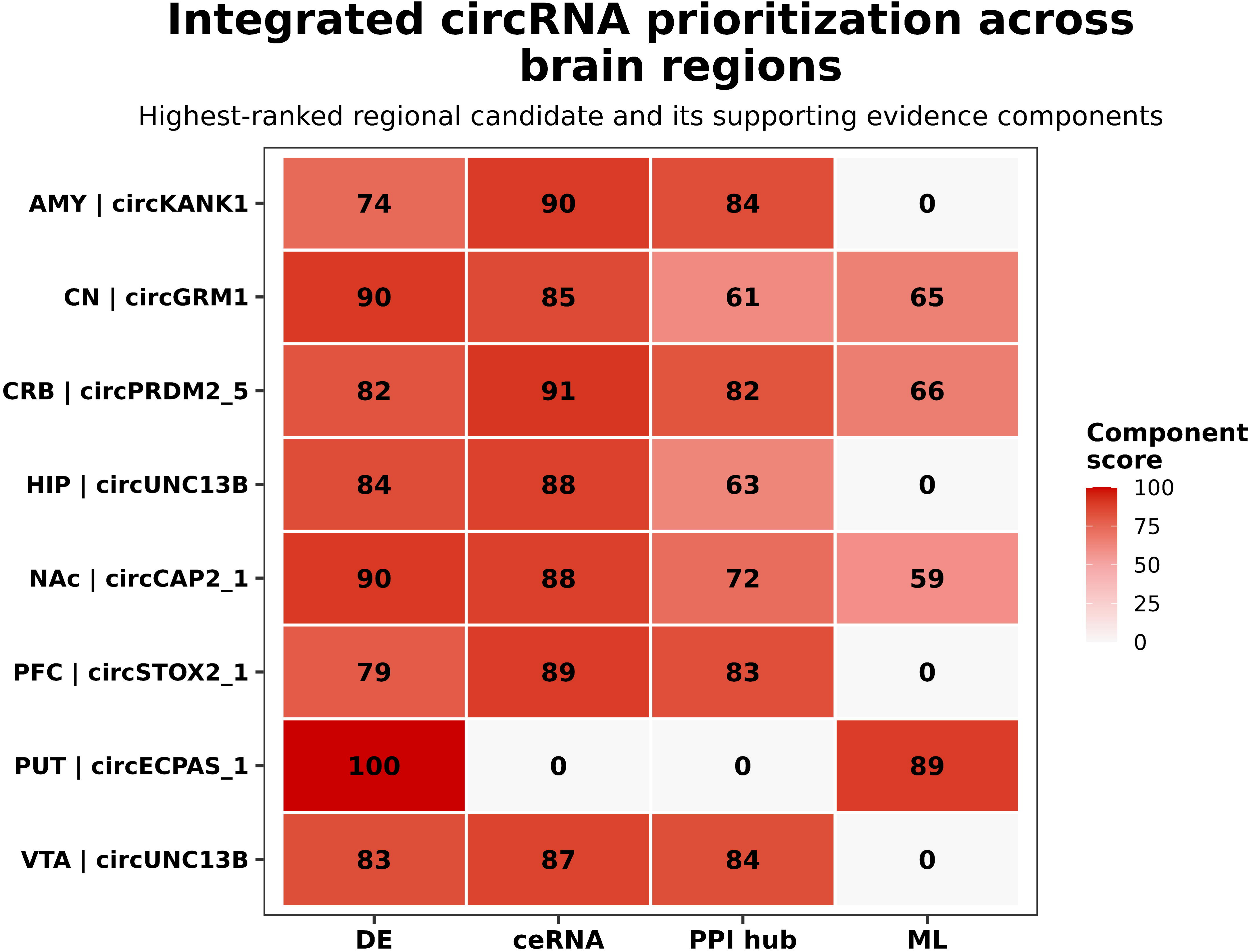
Integrated prioritization of circRNA candidates across brain regions. Evidence from differential expression, ceRNA regulatory-network support, linkage to protein-protein interaction (PPI) hubs, and machine-learning stability was integrated to prioritize circRNA candidates within each brain region. The heatmap summarizes the component evidence and overall prioritization score for the leading regional candidates in each region. Higher scores indicate stronger combined support across the analytical layers evaluated. This integrative analysis identifies candidates for replication and functional validation.

Among these candidates, circPRDM2_5 in CRB, circCAP2_1 in NAc, and circGRM1 in CN had scores greater than 70. These candidates ranked highly under the integrated framework, which combined differential-expression, regulatory-network, hub-linkage, and machine-learning evidence. The contribution of each evidence type may have varied among candidates; therefore, a high integrated score does not imply that all evidence types contributed equally.

CRB had the highest observed classification AUC (0.819), and circPRDM2_5 was the top-ranked integrated candidate in that region. However, this regional AUC reflects the performance of a multi-feature classifier and cannot be attributed to circPRDM2_5 alone. Likewise, the high integrated scores of circCAP2_1 in NAc and circGRM1 in CN indicate relative prioritization within the framework, not demonstrated causal contributions to AUD.

Seven distinct circRNAs occupied the eight top-ranked regional positions. circUNC13B was the only candidate ranked first in more than one region, appearing in both HIP and VTA. This repeated ranking identifies circUNC13B as a candidate for further investigation but does not establish a shared mechanism across these regions. Overall, the prioritization analysis highlights candidates for replication and functional characterization; independent validation is needed to establish their biological relevance.

## Discussion

This study profiled circRNA expression across eight brain regions in postmortem tissue from individuals with AUD and matched controls. Across the regions, 636 unique circRNAs met the differential expression criterion (*P* < 0.05 & |FC| ≥ 2.0), with the most showing region-specific patterns; four remained significant after FDR correction. Host-gene enrichment analyses identified three FDR-significant pathways, while regulatory-network analyses and machine-learning models generated additional candidates for follow-up. Together, these findings offer a multi-region view of circRNA associations with AUD, while underscoring that most individual associations and predicted regulatory relationships should be considered exploratory.

### Regional heterogeneity and differentially expressed circRNA

The principal finding was the regional variation in circRNA expression. Of the 636 unique circRNAs meeting the differential expression criterion, 568 (89.3%) were identified in only one region, and only one, i.e., circTFAP4, was detected as differentially expressed in four regions (AMY, CRB, PUT, and VTA) (Figure 2). This pattern is consistent with reports that circRNA expression in the brain can vary by tissue and cell type ^15^. Differences in cellular composition, transcriptional activity, and splicing environments among brain regions may contribute to this variation, given the role of cis-acting sequences and trans-acting splicing factors in circRNA biogenesis ^19, 20^. Chronic alcohol exposure has been shown to reshape the splicing regulatory environment through epigenetic and post-transcriptional mechanisms ^21^. The present bulk-tissue data, however, cannot determine which of these factors account for the observed regional patterns.

Four circRNAs (circB3GNT5 in CN, circECPAS_1 and circSLC8A1 in PUT, and circTRAPPC6B in VTA) remained significant after FDR correction (Supplementary Table 2). CircSLC8A1 showed pronounced downregulation in PUT, whereas circECPAS_1 was upregulated in the same region. Their host genes have functions that could motivate further investigation: *SLC8A1* encodes a sodium-calcium exchanger involved in calcium homeostasis ^22^, while *ECPAS* is associated with the ubiquitin-proteasome system ^23^. These annotations provide biological context but do not establish that the circRNAs affect host-gene function or calcium and protein-quality-control pathways. Similarly, the associations of circB3GNT5 and circTRAPPC6B with genes involved in glycan biosynthesis and vesicular trafficking, respectively, generate hypotheses that require direct testing.

Most circRNA associations met the nominal significance threshold but did not survive multiple-testing correction. They should therefore be regarded as candidates for replication rather than established AUD-associated changes. The recurrence of circTFAP4 across four regions (AMY, CRB, PUT, and VTA) is also of interest. TFAP4 has been implicated in neuronal differentiation, and its dysregulation has been associated with neurodevelopmental disorders ^24^. However, the regional expression direction and functional consequence of circTFAP4 require further examination. Its detection in multiple regions alone does not demonstrate a shared regulatory mechanism.

### Functional enrichment of circRNA host genes

Host-gene enrichment analyses identified three pathways that remained significant after FDR correction: positive enrichment of *Lysine Degradation* and negative enrichment of *PRC2.2 Activation by H2AK119 Ubiquitination* in AMY, and negative enrichment of *Long-term Potentiation* in VTA (Figure 3). These findings suggest that the ranked host-gene sets include genes associated with metabolic, chromatin-related, and synaptic-plasticity pathways. The other region-specific pathway findings did not survive FDR correction and should be interpreted as exploratory.

Importantly, the enrichment analysis ranks genes according to the differential expression statistics of their associated circRNAs. It does not directly measure host-gene mRNA expression. Accordingly, the positive and negative normalized enrichment scores (NES) describe the position of host genes in the ranked circRNA-associated list; they do not establish that the host genes themselves were upregulated or downregulated. Nor do they demonstrate that circRNA changes caused alterations in the corresponding pathways.

The VTA *Long-term Potentiation* enrichment is consistent with the importance of synaptic plasticity in reward-related circuits ^25^, and the AMY enrichments of *Lysine Degradation* and *PRC2.2 Activation by H2AK119 Ubiquitination* motivate further study of metabolic and chromatin-associated processes. However, interpreting these results mechanistically requires direct measurements of the relevant host-gene transcripts, proteins, and pathway activity. In particular, the observed negative NES for *Long-term Potentiation* does not by itself show that synaptic potentiation was reduced in VTA tissue or that circRNAs mediated such a change.

### Candidate circRNA-miRNA-mRNA networks and protein hubs

Integration of sequence-based circRNA-miRNA predictions with miRNA-mRNA target evidence produced extensive candidate networks. However, only a small fraction of regional triplet occurrences met the stringent criteria for coordinated expression and expected ceRNA directionality. This difference is important: the broad networks represent computationally supported candidate interactions, whereas the stringent subset provides observational evidence of coordinated expression in the expected direction. Neither establishes direct binding, miRNA sequestration, or causal regulation.

The broad network size also differed substantially among regions, but the number of predicted triplets should not be interpreted as a measure of regulatory activity or biological importance. It depends in part on the sequences available for prediction and the miRNA-mRNA interaction databases used. The concentration of expression-supported triplets in HIP and PUT, despite larger broad candidate networks in some other regions, further illustrates that predicted connectivity and expression evidence are distinct analytical features.

PPI analysis revealed regionally distinct networks and candidate hub proteins, including MYC, CTNNB1, and FOXO1, which appeared in multiple regions (Fig. 4 and Fig. 5). Their recurrence may indicate overlap among the selected regional target-gene sets. However, STRING edges represent high-confidence protein associations and do not necessarily indicate direct physical interactions. Likewise, hub status reflects a protein’s centrality within the constructed network and does not establish its functional importance in AUD.

The hub-linked subnetworks connected selected PPI hubs to predicted upstream circRNA-miRNA interactions (Fig. 5). Only one hub-associated candidate in HIP met the stringent expression criteria for all three RNA species (circDLG1-hsa-miR-138-5p-CALML4). Accordingly, these subnetworks should be viewed as a framework for prioritizing potential relationships, rather than as evidence that the selected circRNAs regulate the hubs. Experimental validation is needed to assess binding and regulatory effects, for example, by perturbing circRNA expression and measuring the corresponding miRNAs and target transcripts or proteins.

### Machine-learning classification and integrated prioritization

The machine-learning analyses showed variation in classification performance across regions. The highest observed AUCs were in CRB and PUT, with the strongest models using three circRNAs (Fig. 6). These results suggest that the expression profiles in those regions may contain discriminatory information in this dataset. They do not establish that motor-related regions have more uniform AUD-associated changes than reward-related regions, nor do they demonstrate diagnostic utility.

Each regional model was based on 24 samples, and no independent validation cohort was available. Under these conditions, cross-validated performance estimates may be unstable, and feature-selection frequencies should not be interpreted as proof that a circRNA is a reproducible biomarker. The circRNAs selected by machine learning provide candidates for further study, particularly when they also appear in other analyses. Such overlap is useful for prioritization, but because the analyses draw on the same or related datasets, it does not constitute independent replication.

The integrated scoring framework likewise offers a way to rank candidates, not a measure of statistical significance or causal probability. Scores combine evidence from analyses with different assumptions and potentially overlapping data. Thus, high-ranked candidates, including circPRDM2_5 in CRB, circCAP2_1 in NAc, circGRM1 in CN, circECPAS_1 in PUT, and circUNC13B in HIP and VTA, should be viewed as priorities for follow-up rather than validated functional regulators. The repeated top ranking of circUNC13B in HIP and VTA is notable but does not establish that it acts through the same mechanism in both regions.

The host genes of these candidates provide a basis for generating testable hypotheses. For example, PRDM2 has been implicated in alcohol-related phenotypes in animal studies ^26^, CAP2 is associated with actin dynamics and neuronal structure ^27^, GRM1 encodes a receptor involved in glutamatergic signaling and synaptic plasticity ^28^, and UNC13B contributes to presynaptic vesicle priming ^29^. These functions make the corresponding circRNAs of interest but do not demonstrate that the circRNAs alter host-gene expression or protein function. Isoform-specific characterization and functional experiments are needed to assess their roles.

### Limitations

Several limitations should be considered. First, the cohort comprised 12 AUD cases and 12 controls. This sample size limits power to detect modest effects and contributes to the predominance of nominal over FDR-significant circRNA associations. Replication in larger independent cohorts is needed before most candidates can be considered robust. Second, donors were of European Australian ancestry, limiting the generalizability of the findings to populations with other ancestries. Third, bulk RNA sequencing does not resolve cell-type-specific circRNA expression. Differences among neurons, glia, vascular cells, and other cell populations may contribute to apparent regional differences or case-control associations. Future work using methods optimized for circRNA detection at single-cell, single-nucleus, or spatial resolution could help identify the cell types involved. Fourth, the regulatory networks rely on sequence-based circRNA-miRNA predictions, database-derived miRNA-mRNA interactions, and expression patterns. Reconstructed circRNA sequences may not capture all full-length isoforms, and predicted interactions require experimental validation. Coordinated expression is not sufficient to demonstrate direct molecular competition or causal regulation. Fifth, the samples are postmortem, and factors such as agonal state, tissue pH, and postmortem interval may influence molecular measurements despite covariate adjustment. Sixth, the machine-learning analyses used small regional datasets and lacked external validation. Their performance estimates and selected features should therefore be interpreted as exploratory. Finally, the integrated prioritization scores are heuristic, and the analytical components are not independent lines of evidence. The scores are useful for organizing candidates but should not be interpreted as probabilities of biological function or clinical performance.

### Conclusions

This study provides the first comprehensive, multi-region characterization of circRNA dysregulation across eight reward- and motor-related brain regions in human AUD. Our findings substantially expand the circRNA literature addiction neurobiology, illuminate the post-transcriptional regulatory landscape of AUD, and identify region-specific circRNA-mediated networks as key contributors to addiction-related neuroadaptation. The prioritized circRNA candidates emerging from these analyses offer promising leads for future biomarkers and therapeutic development in AUD.

## Methods

### Human postmortem brain tissues and RNA-sequencing datasets

We performed ribosomal RNA-depleted RNA-sequencing (rRNA-depleted RNA-seq) and small RNA sequencing (small RNA-seq) on postmortem brain tissue from 12 individuals with alcohol use disorder (AUD) and 12 control individuals. Each group included six males and six females. Samples were collected from eight brain regions: the amygdala (AMY), caudate nucleus (CN), cerebellum (CRB), hippocampus (HIP), nucleus accumbens (NAc), prefrontal cortex (PFC), putamen (PUT), and ventral tegmental area (VTA). In total, the study included 192 brain-region samples from 24 donors (24 donors × 8 regions). Tissue was obtained from the New South Wales Brain Tissue Resource Centre (NSWBTRC) at the University of Sydney, Australia. Donors were of European Australian ancestry and had no reported history of illicit drug abuse, schizophrenia, or bipolar disorder. AUD status was determined according to DSM-IV criteria ^30^, and control donors had no history of AUD. Donor characteristics are provided in Supplementary Table 1.

The rRNA-depleted RNA-seq data are available in the NCBI Gene Expression Omnibus (GEO) under accession GSE181982 and have previously been analysed for AUD-associated mRNA and long noncoding RNA expression (lncRNAs) ^31, 32^. The small RNA-seq data are available in the NCBI GEO under accession GSE181520 and have previously been analysed for AUD-associated microRNAs (miRNAs) expression and miRNA-mRNA networks ^32^. In the present study, we integrated the mRNA and miRNA differential expression results from both datasets ^32^ to characterize circRNA-miRNA-mRNA networks across the eight brain regions.

### RNA-seq processing and circRNA quantification

Raw sequencing reads were assessed using FastQC ^33^ and aligned to the human reference genome (GRCh38/hg38) using STAR, with chimeric alignment detection enabled to identify candidate back-splice junctions (BSJs) ^34^. CircRNAs were detected and quantified using the DCC pipeline ^35^. Reads spanning a BSJ were used as evidence of circRNA expression and for quantification. DCC generated two outputs: CircCoordinates, containing genomic coordinates and annotation information, and CircRNACounts, containing raw BSJ read counts. These outputs were joined using circRNA identifiers. CircRNAs with no supporting BSJ reads in a sample were assigned a count of zero. CircRNAs detected in fewer than four samples across the full dataset were excluded. After this filtering, the expression matrix contained 8,795 circRNAs across 192 samples.

### Region-specific filtering, normalization, and quality control

CircRNA filtering was performed separately for each brain region, which contained 24 samples (12 AUD cases and 12 controls). A circRNAs was retained in a region if it had a nonzero BSJ count in at least 13 of the 24 samples. This filter was applied independently in each region to retain adequately detected transcripts while preserving region-specific expression patterns. The resulting datasets contained 3,204 circRNAs in AMY, 3,298 in CN, 2,670 in CRB, 2,929 in HIP, 3,252 in NAc, 3,201 in PFC, 3,216 in PUT, and 2,925 in VTA. Across the eight regional datasets, 4,097 unique circRNAs were represented.

Within each region, raw BSJ counts were normalized using the trimmed mean of M-values (TMM) method implemented in edgeR ^36^. The normalized counts were then analysed using limma-voom to model the mean-variance relationship and calculate log_2_ counts per million (log_2_CPM) values and observation-level precision weights ^37^. Quality control was conducted separately for each brain region and included principal component analysis (PCA), sample-to-sample Pearson correlation heatmaps, assessment of variance associated with sample covariates, and PCA-based outlier detection. To evaluate potential associations between sample characteristics and major sources of variation, we assessed the proportion of variance explained (R²) by diagnosis, sequencing set, age, sex, and RNA integrity number (RIN) for the leading principal components.

Samples had been processed in two sequencing sets, each containing 96 samples (Supplementary Table 1). Each set included six AUD cases and six controls per brain region, with sex balanced across groups. For batch-effect assessment and visualization, ComBat from the sva package (v3.52.0) ^38^ was applied to the voom -transformed log_2_CPM values, with sequencing set specified as the batch variable. Diagnosis, mean-centered age, sex, and mean-centered RIN were included as protected covariates. PCA, sample correlations, covariate-associated variance, and outlier diagnostics were examined before and after correction. ComBat-corrected values were used only for quality control assessment and visualization. Primary differential expression analyses used the uncorrected voom-transformed expression values and precision weights, with sequencing set included as a covariate in the statistical model.

### Differential expression analysis

Differential expression analyses were conducted separately for each brain region using limma (v3.60.0) ^39^. For each circRNA, we fitted a weighted linear model to the TMM-normalized, voom-transformed expression values. The model was: Expression ∼ Diagnosis + Age + Sex + RIN + Sequencing Set. Age and RIN were mean-centered. Controls were the reference group; therefore, the diagnosis coefficient estimated the AUD-versus-control log_2_ fold change (log_2_FC). Linear models were fitted using lmFit, followed by empirical Bayes moderation using eBayes. Additional trend moderation was not applied because the mean-variance relationship had been modelled by voom.

For each circRNA, we obtained the log_2_FC, average expression, moderated t-statistic, nominal *P* value, Benjamini-Hochberg false discovery rate (FDR)-adjusted *P* value, and B-statistic. Positive log_2_FC values indicated higher expression in AUD; negative values indicated lower expression. The primary differential expression criterion was unadjusted *P* < 0.05 and |log2FC| ≥ 1, corresponding to an absolute fold change of at least two. Cross-region comparisons used the finalized region-specific results without additional statistical testing. CircRNAs meeting the primary criterion in one region were classified as region-specific; those meeting it in two or more regions were classified as shared. Shared circRNAs were further categorized by the direction of their log_2_FC values as consistently upregulated, consistently downregulated, or directionally mixed. Overlap among regions was summarized using an UpSet plot (Figure 2).

### Host-gene annotation and gene set enrichment analysis

CircRNAs were annotated to candidate host genes using their genomic BSJ coordinates and GENCODE version 49 annotations for GRCh38 ^40^. CircRNA intervals were compared with annotated gene boundaries. When an interval overlapped multiple genes, genes that fully encompassed the interval were prioritized, followed by the gene with the greatest genomic overlap. CircRNAs without an overlapping gene annotation were assigned to the nearest gene on the same chromosome. CircRNAs without a suitable gene assignment were classified as unmapped. Original genomic identifiers were retained, and mapped circRNAs were also assigned standardized host-gene-based names for downstream analyses.

Host-gene annotations were combined with the region-specific differential expression results to produce ranked lists for gene set enrichment analysis (GSEA). When multiple circRNAs mapped to the same host gene, one circRNA was selected to represent that gene: the circRNA with the smallest nominal *P* value was selected, with the largest absolute log_2_FC used to resolve ties. Host genes were ranked by the moderated t-statistic of the selected circRNA.

Preranked GSEA was performed independently for each brain region using the multilevel algorithm in fgsea (version 1.30.0) ^41^. Gene sets were obtained from Molecular Signatures Database (MSigDB), version 2026.1 ^42^, and included KEGG Legacy, KEGG Medicus, and Gene Ontology (GO) Biological Process (BP), Cellular Component (CC), and Molecular Function (MF) collections. Gene sets containing 5-500 genes were included in the analysis.

Normalized enrichment scores (NES) were used to describe the direction and magnitude of enrichment. Positive NES values indicated enrichment toward genes associated with circRNAs having higher expression in AUD; negative values indicated enrichment toward genes associated with circRNAs having lower expression in AUD. Statistical significance was assessed using nominal *P* values and Benjamini-Hochberg FDR correction ^43^. Pathways with FDR-adjusted *P* < 0.05 were considered statistically significant. Pathways with nominal *P* < 0.05 but without FDR significance were considered exploratory.

### Construction and functional annotation of circRNA-miRNA-mRNA networks

#### circRNA-miRNA interaction prediction

Candidate circRNA-miRNA-mRNA networks were constructed by integrating sequence-based circRNA-miRNA predictions, miRNA-mRNA target evidence, and region-specific expression data. Network construction and expression-based filtering were treated as separate stages so that candidate interactions could be distinguished from triplets showing coordinated AUD-associated expression. CircRNAs meeting the primary differential-expression criterion (unadjusted *P* < 0.05 and |log2FC| ≥ 1) were considered for sequence reconstruction using GENCODE version 49 transcript annotations and the GRCh38 reference genome ^40^. For each eligible circRNA, the compatible annotated transcript was selected, and exonic segments overlapping the circRNA interval were assembled according to transcript strand. Strand-aware sequences were extracted using BEDTools ^44^. Because BSJ coordinates do not uniquely specify internal alternative-splicing patterns, reconstructed sequences were treated as annotation-supported candidate sequences, not experimentally confirmed full-length circRNA isoforms. Two sequence representations were prepared to account for the circular structure of circRNAs. First, the first 50 nucleotides of each reconstructed sequence were appended to its 3′ end to represent potential binding sites spanning or adjacent to the BSJ. Second, BSJ-centered sequences were generated by joining up to 100 nucleotides from either side of the circular junction. Both representations were screened against mature human miRNA sequences from miRBase ^45^ using miRanda ^46^ and RNAhybrid ^47^.

MiRanda predictions were retained if they had an alignment score ≥ 155, binding energy ≤ −20 kcal/mol, and met the specified strict seed-pairing requirements. RNAhybrid predictions were retained if they had a minimum free energy ≤ −20 kcal/mol and nominal *P* ≤ 0.05. For sequences exceeding RNAhybrid target-length limits, overlapping 500-nucleotide windows with 50-nucleotide overlaps were analysed. Predicted binding sites were mapped to the corresponding circRNA sequences, and redundant binding sites and circRNA-miRNA pairs were removed. The primary circRNA-miRNA network included only pairs supported by both algorithms. Predicted BSJ-associated binding sites were retained as additional interaction annotations.

#### miRNA-mRNA target evidence and triplet construction

MiRNA-mRNA interactions were obtained using the multiMiR R package ^48^, which integrates experimentally supported and computationally predicted interactions. Experimental evidence was retrieved from miRecords, miRTarBase, and TarBase. Computational predictions were obtained from TargetScan, miRDB, DIANA-microT, PITA, PicTar, and miRWalk. Experimentally supported interactions were retained when source records indicated a positive functional miRNA-target relationship. Interactions supported only by computational predictions were retained if present in at least three independent prediction databases, including at least one of TargetScan, miRDB, or DIANA-microT. Negative, nonfunctional, ambiguous, and insufficiently supported interactions were excluded from the primary network.

For descriptive purposes, miRNA-mRNA interactions were assigned to three mutually exclusive evidence categories: Tier 1, supported by both strong experimental evidence and the required computational evidence; Tier 2, experimentally supported but not meeting the additional computational-consensus criterion; and Tier 3, supported only by predictions meeting the predefined multi-database criterion. These interaction-evidence categories were distinct from the expression-support categories assigned to complete circRNA-miRNA-mRNA triplets.

Consensus circRNA-miRNA pairs were joined to eligible miRNA-mRNA interactions through their shared mature miRNA identifiers to generate circRNA-miRNA-mRNA triplets. Duplicate triplets were removed while retaining interaction-evidence annotations. Broad candidate networks were constructed separately for each brain region using eligible differentially expressed circRNAs as anchors. Their predicted miRNA and mRNA partners were retained regardless of whether those partners individually met differential expression significance thresholds. Regional circRNA expression results were integrated with the corresponding miRNA and mRNA differential expression information ^32^ to annotate each triplet with AUD-associated expression direction and statistical evidence.

Triplet directionality was assessed according to the canonical ceRNA model: circRNA and miRNA expression were expected to change in opposite directions, as were miRNA and mRNA expression, yielding concordant circRNA and mRNA directions. The two patterns considered were: (1) increased circRNA, decreased miRNA, and increased mRNA; and (2) decreased circRNA, increased miRNA, and decreased mRNA.

#### Expression-support categories and representative subnetworks

Triplets in the broad regional networks were assigned to four hierarchical expression-support categories. Tier A comprised direction-consistent triplets in which all three RNA components had nominal *P* < 0.05. Tier B comprised additional direction-consistent triplets meeting the relaxed nominal *P* < 0.10 criterion but not Tier A. Tier C included triplets with partial miRNA or mRNA expression support that did not satisfy the complete three-component direction-consistency criteria. Tier D comprised the remaining binding-supported triplets without sufficient coordinated expression evidence for assignment to the higher tiers.

A complementary analysis was performed without applying the initial |log_2_FC| ≥ 1 circRNA filter. This analysis required all three RNA components to have nominal *P* < 0.05 and meet the direction-consistency criterion. A sensitivity analysis used the corresponding nominal *P* < 0.10 threshold. These complementary analyses were treated separately from the initial fold-change-restricted broad-network classification. Directional agreement was considered observational support, not evidence of direct binding, molecular competition, or causal regulation.

For network visualization and downstream analyses, five representative circRNAs were selected independently in each brain region. CircRNAs were ranked primarily according to the number of associated triplets containing experimentally supported miRNA-mRNA interactions, followed by the total number of supported triplets, the number of distinct connected miRNAs, and the number of distinct target genes. Regional expression evidence and consistency with the expected ceRNA directionality were retained as additional annotations.

For each selected circRNA, up to five miRNA partners were retained, and each selected miRNA was connected to up to eight target mRNAs. Experimentally supported miRNA-mRNA interactions were prioritized over prediction-only interactions when reducing subnetworks. Network processing and visualization were performed in R using packages including data.table, igraph, and ggplot2.

#### Functional enrichment of representative networks

Over-representation analysis (ORA) was performed on unique target mRNAs in each representative regional subnetwork. For each region, the background gene universe comprised all unique target genes in that region’s broad candidate network. Analyses included Gene Ontology (GO) Biological Process (BP), Cellular Component (CC), and Molecular Function (MF) collections, as well as KEGG Legacy and KEGG Medicus pathways. Gene sets containing 3-500 genes were tested. *P* values was adjusted using the Benjamini-Hochberg FDR correction [Benjamini and Hochberg 1995]. FDR-adjusted *P* < 0.05 defined significant enrichment; pathways with nominal *P* < 0.05 but without FDR significance were retained for exploratory interpretation. Where the number of genes permitted, enrichment analyses were also performed using the stringent expression-supported triplet subset.

### Protein-protein interaction analysis and candidate hub identification

Protein-protein interaction (PPI) networks were constructed using target genes associated with the five prioritized circRNAs in each regional representative ceRNA subnetwork. Gene symbols were mapped to human proteins using the STRINGdb R package ^49^ and STRING version 12.0 ^50^, restricted to *Homo sapiens* (NCBI taxonomy ID: 9606). Exact gene symbols matching was used; a limited number of historical gene symbols were standardized to current STRING-preferred symbols before mapping. Fuzzy or approximate gene-name matching was not used.

Protein associations were retrieved from STRING, and only associations with a combined confidence score ≥ 700 were retained. Duplicate undirected associations and self-loops were removed. STRING integrates experimental, curated, computational, and other evidence; accordingly, network edges were interpreted as high-confidence protein associations, not necessarily as experimentally demonstrated direct physical interactions. For each brain region, an undirected protein-association graph was constructed from the retained high-confidence interactions. Successfully mapped proteins without qualifying associations were retained as isolated nodes. Connected components were identified, and their sizes were summarized. The largest connected component was selected for regional hub identification. STRING PPI enrichment analysis was performed for each regional protein set to determine whether the observed number of associations exceeded that expected for a randomly selected set of proteins of comparable size from the human proteome. Regional network summaries included input-gene and mapped-protein counts, retained high-confidence associations, connected components, and the corresponding STRING PPI enrichment significance.

Candidate hub proteins were identified within the largest connected component of each regional network using four complementary graph-theoretical centrality measures: degree centrality, normalized betweenness centrality, normalized harmonic centrality, and weighted eigenvector centrality. Degree centrality quantified the number of direct protein associations; betweenness centrality characterized the extent to which proteins occupied positions along shortest paths; harmonic centrality summarized their proximity to other proteins within the connected network; and eigenvector centrality evaluated connectivity to other highly connected proteins.

Each protein was ranked separately according to the four centrality measures. A composite hub-ranking score was calculated as the arithmetic mean of the four corresponding rank positions, with lower composite scores indicating stronger overall centrality. Proteins were ordered according to this composite ranking, and the 20 highest-ranked proteins in each region were retained as candidate hubs. The 10 highest-ranked proteins were additionally selected for focused cross-regional comparisons and subsequent construction of hub-linked ceRNA regulatory subnetworks. This distinction preserved the broader regional hub catalogue while restricting the downstream regulatory reconstruction to a manageable set of highly prioritized proteins.

To provide additional biological context, regional hub proteins were linked to their corresponding mRNA targets within the representative ceRNA networks and annotated with the associated upstream circRNAs and miRNAs. These annotations preserved the relationship between protein-network centrality and the predicted regulatory interactions identified in the preceding analyses. Hub proteins were also evaluated for representation among target genes associated with FDR-significant brain- or AUD-related pathways identified during the functional enrichment analyses of representative ceRNA subnetworks. Alcohol- and ethanol-response-related pathway annotations were recorded where applicable.

Cross-region comparisons were conducted to identify recurrent candidate hubs. Proteins appearing among the top-ranked hubs in at least two brain regions were classified as recurrent. For each recurrent protein, we summarized its regional distribution, best and mean composite ranks, maximum degree within the corresponding largest connected component, and available functional annotations. Cross-region comparisons focused on the top 10 hubs in each region, while the top 20 hubs were retained for broader regional characterization. Network centrality and pathway membership were considered computational evidence for prioritizing candidates, not proof of their causal involvement in AUD.

### Construction of PPI hub-linked ceRNA subnetworks

Hub-linked ceRNA subnetworks were constructed separately for each brain region by connecting the 10 highest-ranked PPI hubs to their corresponding circRNA-miRNA-mRNA interactions. Hub genes were matched to mRNA targets in the regional representative ceRNA network using the normalized gene symbols retained during STRING mapping. Only exact matches were accepted; fuzzy or approximate matching was not performed. For each matched hub gene, associated circRNA-miRNA-mRNA triplets were extracted from the regional network and represented as directed circRNA → miRNA → hub-associated mRNA paths. STRING protein-association edges were not included as regulatory edges; PPI centrality was used only to select downstream target genes for reconnection to their upstream RNA interactions.

Each hub-linked regulatory relationship retained its circRNA-miRNA prediction evidence and miRNA-mRNA target-support annotations. Hub nodes were annotated with regional composite PPI rank, centrality measures, and available AUD-associated expression evidence. CircRNA nodes retained their regional differential expression direction, host-gene annotation, and relevant expression statistics. Where available, complete three-RNA direction-consistent expression support was also recorded.

Hub genes were annotated for representation in FDR-significant brain- or AUD-related pathways from the corresponding regional ceRNA enrichment analyses. Alcohol- and ethanol-response annotations were recorded separately where applicable. These annotations provided biological context but were not considered evidence of direct circRNA-mediated regulation. For each region, summaries included the numbers of circRNAs, miRNAs, hub genes, unique triplets, and directed regulatory edges. Cytoscape-compatible node and edge tables and hub-linked triplet tables were generated. Recurrent hubs and shared miRNA-hub gene relationships were identified across regions; for recurrent hubs, regional occurrence, best and mean composite ranks, maximum degree, and available functional annotations were summarized.

No new differential expression, protein-interaction, or pathway-enrichment analyses were conducted during hub-linked subnetwork reconstruction. The resulting graphs integrate existing computational evidence and are intended to prioritize relationships for further study, not to represent experimentally confirmed ceRNA mechanisms.

### Machine-learning classification

Machine-learning analyses were performed independently for each brain region to assess whether circRNA expression profiles could distinguish AUD cases from controls. Each regional dataset comprised 24 samples (12 AUD cases and 12 controls). Analyses used region-specific voom-transformed expression matrices before ComBat batch correction. ComBat-adjusted values were excluded because batch-correction parameters had been estimated from the full regional datasets, potentially allowing information from held-out samples to influence cross-validation. Classification performance was evaluated by leave-one-out cross-validation (LOOCV) ^51^. In each of 24 folds, one sample was held out, and the remaining 23 samples were used for training. Covariate adjustment, differential expression-based feature ranking and selection, scaling, and classifier fitting were performed within the training set.

To reduce variation associated with clinical and technical covariates while preserving AUD-related expression differences, nuisance-variable adjustment was performed separately within each training fold. Linear models incorporating diagnosis, age, sex, RIN, and sequencing batch (Set) were fitted using the training expression data. Age and RIN were centered using training-sample means, which were also applied to the held-out sample. Contributions from age, sex, RIN, and Set were removed from the training and held-out expression values using training-derived coefficients, while retaining the diagnosis-associated component. The held-out diagnosis label was not used in its adjustment.

Feature ranking was repeated independently within each LOOCV training fold using the limma linear-modelling framework ^39^. For each circRNA, the model included diagnosis together with age, sex, RIN, and sequencing Set: Expression ∼ Diagnosis + Age + Sex + RIN + Set. The AUD-versus-control coefficient was evaluated using empirical Bayes moderation through eBayes, with trend modelling enabled for feature ranking. CircRNAs meeting nominal *P* < 0.05 and |log_2_FC| ≥ log2(1.5) were prioritized. If fewer than the required number of circRNAs satisfied these criteria, additional eligible circRNAs were selected according to their training-fold differential-expression rankings. CircRNAs exhibiting zero or near-zero variance after nuisance adjustment were excluded.

Three feature-set sizes were examined: the top 10, top 5, and top 3 circRNAs. Within each fold, Top3 was a subset of Top5, and Top5 was a subset of Top10. Selected features were centered and scaled using means and standard deviations estimated from the training data; these parameters were then applied to the held-out sample.

Two supervised classification algorithms were evaluated for each feature set: a linear support vector machine (SVM) ^52^ and Random Forest (RF) ^53^. The SVM cost parameter was set to 1. RF models used 1,000 trees, with the number of candidate variables at each split set to the floor of the square root of the number of selected circRNA features. Model hyperparameters were specified before evaluation and were not optimized using the held-out data; no additional inner hyperparameter-tuning procedure was performed. Each fitted model generated an AUD-class prediction score or probability for the held-out sample. Classification labels were assigned using the prespecified decision threshold for the corresponding model output. After completing all 24 LOOCV folds, the held-out predictions were combined to calculate the area under the receiver operating characteristic curve (AUC) and threshold-dependent metrics: accuracy, sensitivity, specificity, balanced accuracy, precision, negative predictive value, F1 score, and Matthews correlation coefficient.

Feature-selection stability was measured as the proportion of LOOCV training folds in which each circRNA was selected in the Top10, Top5, or Top3 sets. Selected circRNAs were subsequently annotated for their presence in the representative circRNA-miRNA-mRNA networks and PPI hub-linked regulatory subnetworks. This network information was used only for biological interpretation and was not incorporated into feature ranking, classifier training, or cross-validation-performance estimation.

Following cross-validation, classifiers were additionally fitted using the complete regional datasets to generate final model objects and associated feature lists for exploratory interpretation. These full-data models were not used to estimate classification-performance. Given the small sample size and absence of an independent validation cohort, performance estimates and feature-selection stability were considered exploratory rather than evidence of validated biomarker performance.

### Integrated circRNA candidate prioritization

CircRNAs were prioritized independently within each brain region by integrating evidence from differential-expression analysis, circRNA-miRNA-mRNA network analysis, PPI hub-linked subnetwork analysis, and machine-learning feature-selection stability. The four components were assigned respective weights of 0.30, 0.20, 0.20, and 0.30, giving a total weight of 1.00. Thus, differential expression and machine learning evidence contributed 60% of the total weight, while the two regulatory-network components contributed 40%. Differential expression evidence reflected each circRNA’s regional AUD-associated expression results. The ceRNA component reflected its representation and support in the reconstructed circRNA-miRNA-mRNA networks. PPI hub-linkage evidence reflected connections to prioritized hub genes through the corresponding regulatory subnetworks. Machine-learning evidence was based on feature-selection stability across LOOCV folds. To be included in the machine-learning analysis, a circRNA had to be selected in at least 50% of the corresponding training folds. Membership in a feature set derived from a model fitted to the full dataset alone was not sufficient for inclusion. The four component scores were combined using a weighted sum to calculate an integrated score for each region, and circRNAs were ranked separately within each region. A cross-regional composite score was also calculated by combining the maximum and mean regional integrated scores with the proportion of brain regions showing supporting evidence, weighted at 0.50, 0.30, and 0.20, respectively.

Regional and cross-regional scores were used as heuristic measures of relative analytical support. They were not interpreted as measures of statistical significance, posterior or causal probabilities, or validated diagnostic performance. Because the component analyses used the same or related transcriptomic datasets, their concordance was interpreted as complementary computational support rather than independent replication. Accordingly, prioritized circRNAs were considered candidates for further investigation, not confirmed functional regulators or clinical biomarkers.

## Data availability statement

The raw data supporting the conclusions of this article can be downloaded from the NCBI Gene Expression Omnibus (GEO) database (Accession Numbers: GSE181982 and GSE181520).

## Acknowledgements

The authors are grateful to the New South Wales Brain Tissue Resource Centre (NSWBTRC) at The University of Sydney, Australia for providing alcoholic and control brain tissues for this study. The NSWBTRC is supported by the University of Sydney, the National Health and Medical Research Council of Australia, and the National Institute on Alcohol Abuse and Alcoholism (NIAAA). We also thank the deceased subjects’ next of kin for providing informed written consent for the studies.

## Author contributions

HZ conceived and designed the study. HZ and AP contributed substantially to manuscript writing and drafting. HZ performed tissue dissection and sample preparation. HZ, AP, AK, ASP, and ML conducted data analysis and contributed to interpretation of results. HZ secured funding for the project. All authors contributed to manuscript revision, approved the final version, and agreed to be accountable for all aspects of the work.

## Additional information

## Supplementary information

## References

1. Administration SAaMHS. Key substance use and mental health indicators in the United States: Results from the 2019 National Survey on Drug Use and Health. Rockville, MD: Center for Behavioral Health Statistics and Quality, Substance Abuse and Mental Health Services Administration. Retrieved from: https://www.samhsa.gov/data/report/2019-nsduh-annual-national-report. (2019).

2. Verhulst B, Neale MC, Kendler KS. The heritability of alcohol use disorders: a meta-analysis of twin and adoption studies. Psychol Med 45, 1061–1072 (2015).

3. Zhang H, Gelernter J. Review: DNA methylation and alcohol use disorders: Progress and challenges. Am J Addict 26, 502–515 (2017).

4. Palmisano M, Pandey SC. Epigenetic mechanisms of alcoholism and stress-related disorders. Alcohol 60, 7–18 (2017).

5. Becker HC. Alcohol dependence, withdrawal, and relapse. Alcohol research & health : the journal of the National Institute on Alcohol Abuse and Alcoholism 31, 348–361 (2008).

6. Farris SP, Mayfield RD. RNA-Seq reveals novel transcriptional reorganization in human alcoholic brain. International review of neurobiology 116, 275–300 (2014).

7. Egervari G, Siciliano CA, Whiteley EL, Ron D. Alcohol and the brain: from genes to circuits. Trends Neurosci 44, 1004–1015 (2021).

8. Edenberg HJ, Foroud T. Genetics and alcoholism. Nature reviews Gastroenterology & hepatology 10, 487–494 (2013).

9. Mulligan MK, et al. Toward understanding the genetics of alcohol drinking through transcriptome meta-analysis. Proceedings of the National Academy of Sciences of the United States of America 103, 6368–6373 (2006).

10. Koob GF, Volkow ND. Neurobiology of addiction: a neurocircuitry analysis. Lancet Psychiatry 3, 760–773 (2016).

11. Goldstein RZ, Volkow ND. Dysfunction of the prefrontal cortex in addiction: neuroimaging findings and clinical implications. Nat Rev Neurosci 12, 652–669 (2011).

12. Jeck WR, et al. Circular RNAs are abundant, conserved, and associated with ALU repeats. RNA 19, 141–157 (2013).

13. Memczak S, et al. Circular RNAs are a large class of animal RNAs with regulatory potency. Nature 495, 333–338 (2013).

14. van Rossum D, Verheijen BM, Pasterkamp RJ. Circular RNAs: Novel Regulators of Neuronal Development. Front Mol Neurosci 9, 74 (2016).

15. Rybak-Wolf A, et al. Circular RNAs in the Mammalian Brain Are Highly Abundant, Conserved, and Dynamically Expressed. Molecular cell 58, 870–885 (2015).

16. Chen LL. The biogenesis and emerging roles of circular RNAs. Nat Rev Mol Cell Biol 17, 205–211 (2016).

17. Xu Z, et al. Role of the circular RNAs/microRNA/messenger RNA axis in renal cell carcinoma: From gene regulation to metabolism and immunity. iScience 28, 112183 (2025).

18. Vornholt E, et al. Identifying a novel biological mechanism for alcohol addiction associated with circRNA networks acting as potential miRNA sponges. Addict Biol 26, e13071 (2021).

19. Liu CX, Chen LL. Circular RNAs: Characterization, cellular roles, and applications. Cell 185, 2016–2034 (2022).

20. Chen LL, Yang L. Regulation of circRNA biogenesis. RNA Biol 12, 381–388 (2015).

21. Blokhin IO, et al. Global changes in gene expression and splicing in alcoholic liver disease. Sci Rep 16, (2026).

22. Scranton K, et al. Cardiac function is regulated by the sodium-dependent inhibition of the sodium-calcium exchanger NCX1. Nature communications 15, 3831 (2024).

23. Gorbea C, et al. A protein interaction network for Ecm29 links the 26 S proteasome to molecular motors and endosomal components. The Journal of biological chemistry 285, 31616–31633 (2010).

24. Teixeira JR, Szeto RA, Carvalho VMA, Muotri AR, Papes F. Transcription factor 4 and its association with psychiatric disorders. Translational psychiatry 11, 19 (2021).

25. Luu P, Malenka RC. Spike timing-dependent long-term potentiation in ventral tegmental area dopamine cells requires PKC. J Neurophysiol 100, 533–538 (2008).

26. Barbier E, et al. Dependence-induced increase of alcohol self-administration and compulsive drinking mediated by the histone methyltransferase PRDM2. Molecular psychiatry 22, 1746–1758 (2017).

27. Schneider F, Metz I, Khudayberdiev S, Rust MB. Functional Redundancy of Cyclase-Associated Proteins CAP1 and CAP2 in Differentiating Neurons. Cells 10, (2021).

28. Niswender CM, Conn PJ. Metabotropic glutamate receptors: physiology, pharmacology, and disease. Annu Rev Pharmacol Toxicol 50, 295–322 (2010).

29. Ansari U, et al. Role of the UNC13 family in human diseases: A literature review. AIMS Neurosci 10, 388–400 (2023).

30. American Psychiatric Association. American Psychiatric Association: Diagnostic and Statistical Manual of Mental Disorders, 4th ed. Washington, DC, American Psychiatric Association. (1994).

31. Besong OTO, Koo JS, Zhang H. Brain lncRNA-mRNA co-expression regulatory networks and alcohol use disorder. Genomics 116, 110928 (2024).

32. Lim Y, et al. Exploration of alcohol use disorder-associated brain miRNA-mRNA regulatory networks. Translational psychiatry 11, 504 (2021).

33. Andrews S. FastQC: A quality control tool for high throughput sequence data. *Retrieved from* http://wwwbioinformaticsbabrahamacuk/projects/fastqc, (2010).

34. Dobin A, et al. STAR: ultrafast universal RNA-seq aligner. Bioinformatics 29, 15–21 (2013).

35. Cheng J, Metge F, Dieterich C. Specific identification and quantification of circular RNAs from sequencing data. Bioinformatics 32, 1094–1096 (2016).

36. Robinson MD, McCarthy DJ, Smyth GK. edgeR: a Bioconductor package for differential expression analysis of digital gene expression data. Bioinformatics 26, 139–140 (2010).

37. Law CW, Chen Y, Shi W, Smyth GK. voom: Precision weights unlock linear model analysis tools for RNA-seq read counts. Genome biology 15, R29 (2014).

38. Leek JT, Johnson WE, Parker HS, Jaffe AE, Storey JD. The sva package for removing batch effects and other unwanted variation in high-throughput experiments. Bioinformatics 28, 882–883 (2012).

39. Ritchie ME, et al. limma powers differential expression analyses for RNA-sequencing and microarray studies. Nucleic acids research 43, e47 (2015).

40. Frankish A, et al. GENCODE: reference annotation for the human and mouse genomes in 2023. Nucleic acids research 51, D942–D949 (2023).

41. Korotkevich G, Sukhov V, Sergushichev A. Fast gene set enrichment analysis. bioRxiv, 10.1101/060012 (2021).

42. Liberzon A, Birger C, Thorvaldsdottir H, Ghandi M, Mesirov JP, Tamayo P. The Molecular Signatures Database (MSigDB) hallmark gene set collection. Cell Syst 1, 417–425 (2015).

43. Benjamini Y, Hochberg Y. Controlling the false discovery rate: a practical and powerful approach to multiple testing. Journal of the Royal Statistical Society Series B 57, 289–300 (1995).

44. Quinlan AR, Hall IM. BEDTools: a flexible suite of utilities for comparing genomic features. Bioinformatics 26, 841–842 (2010).

45. Kozomara A, Birgaoanu M, Griffiths-Jones S. miRBase: from microRNA sequences to function. Nucleic acids research 47, D155–D162 (2019).

46. John B, Enright AJ, Aravin A, Tuschl T, Sander C, Marks DS. Human MicroRNA targets. PLoS Biol 2, e363 (2004).

47. Kruger J, Rehmsmeier M. RNAhybrid: microRNA target prediction easy, fast and flexible. Nucleic acids research 34, W451–454 (2006).

48. Ru Y, et al. The multiMiR R package and database: integration of microRNA-target interactions along with their disease and drug associations. Nucleic acids research 42, e133 (2014).

49. Franceschini A, et al. STRING v9.1: protein-protein interaction networks, with increased coverage and integration. Nucleic acids research 41, D808–815 (2013).

50. Szklarczyk D, et al. The STRING database in 2023: protein-protein association networks and functional enrichment analyses for any sequenced genome of interest. Nucleic acids research 51, D638–D646 (2023).

51. Austin GI, Pe’er I, Korem T. Distributional bias compromises leave-one-out cross-validation. Sci Adv 11, eadx6976 (2025).

52. Cortes C, Vapnik V. Support-vector networks. Machine Learning 20, 273–297 (1995).

53. Breiman L. Random Forests. Machine Learning 45, 5–32 (2001).

