## Supplemental Materials for "Altered circRNA expression and regulatory networks across eight human brain regions in alcohol use disorder"

**(Supplementary Information)**

**Supplementary Fig. 1 | Numbers and directional proportions of differentially expressed circRNAs across eight brain regions.**

**Supplementary Fig. 2 | Protein-protein interaction (PPI) networks and candidate hub proteins across eight brain regions.**

**Supplementary Table 1. Demographic details of brain tissue samples.**

**Supplementary Table 2. Top 15 differentially expressed circRNAs in each brain region.**

**Supplementary Table 3. Functional enrichment of circRNA host genes.**

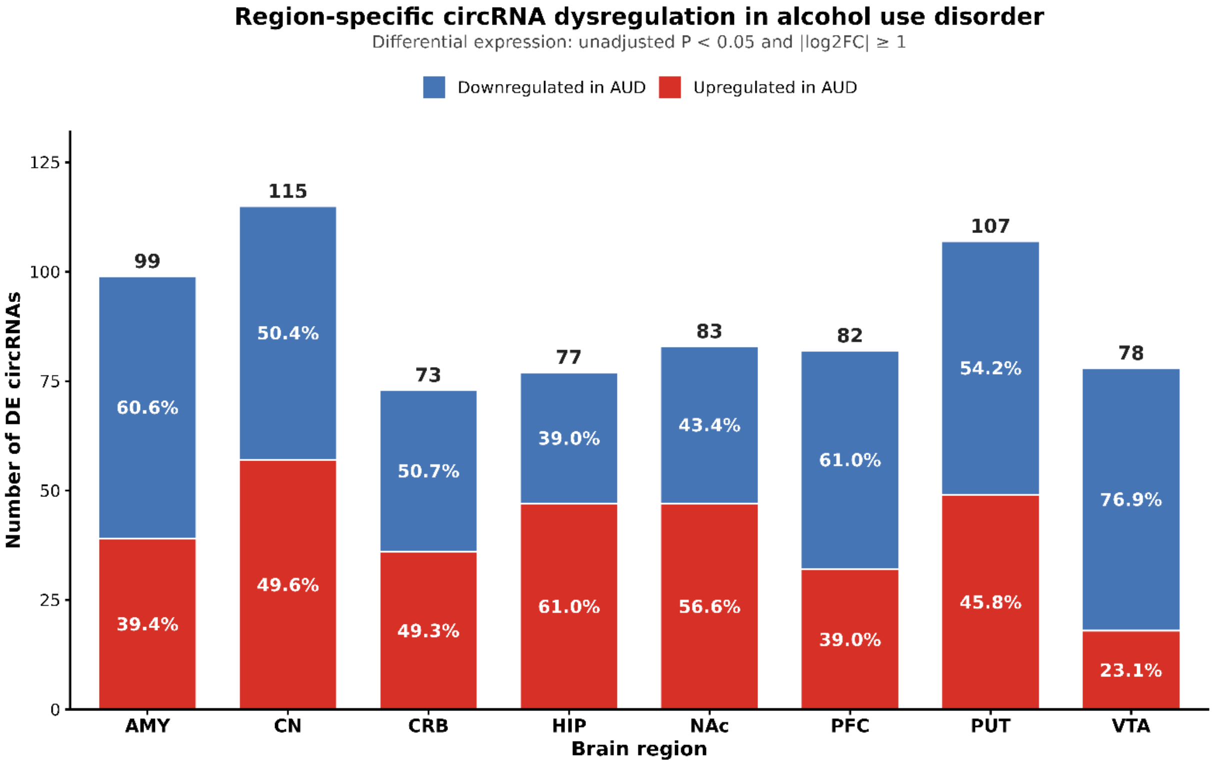

**Supplementary Fig. 1 | Numbers and directional proportions of differentially expressed circRNAs across eight brain regions.**

Stacked bars show the numbers of circRNAs nominally differentially expressed in individuals with AUD relative to controls in each brain region, using unadjusted $P < 0.05$ and $|\log_2 FC| \geq 1$. Red and blue segments indicate upregulated and downregulated circRNAs, respectively. Percentages within each colored segment represent the proportion of that region’s differentially expressed circRNAs in the corresponding direction. The total number of differentially expressed circRNAs is shown above each bar.

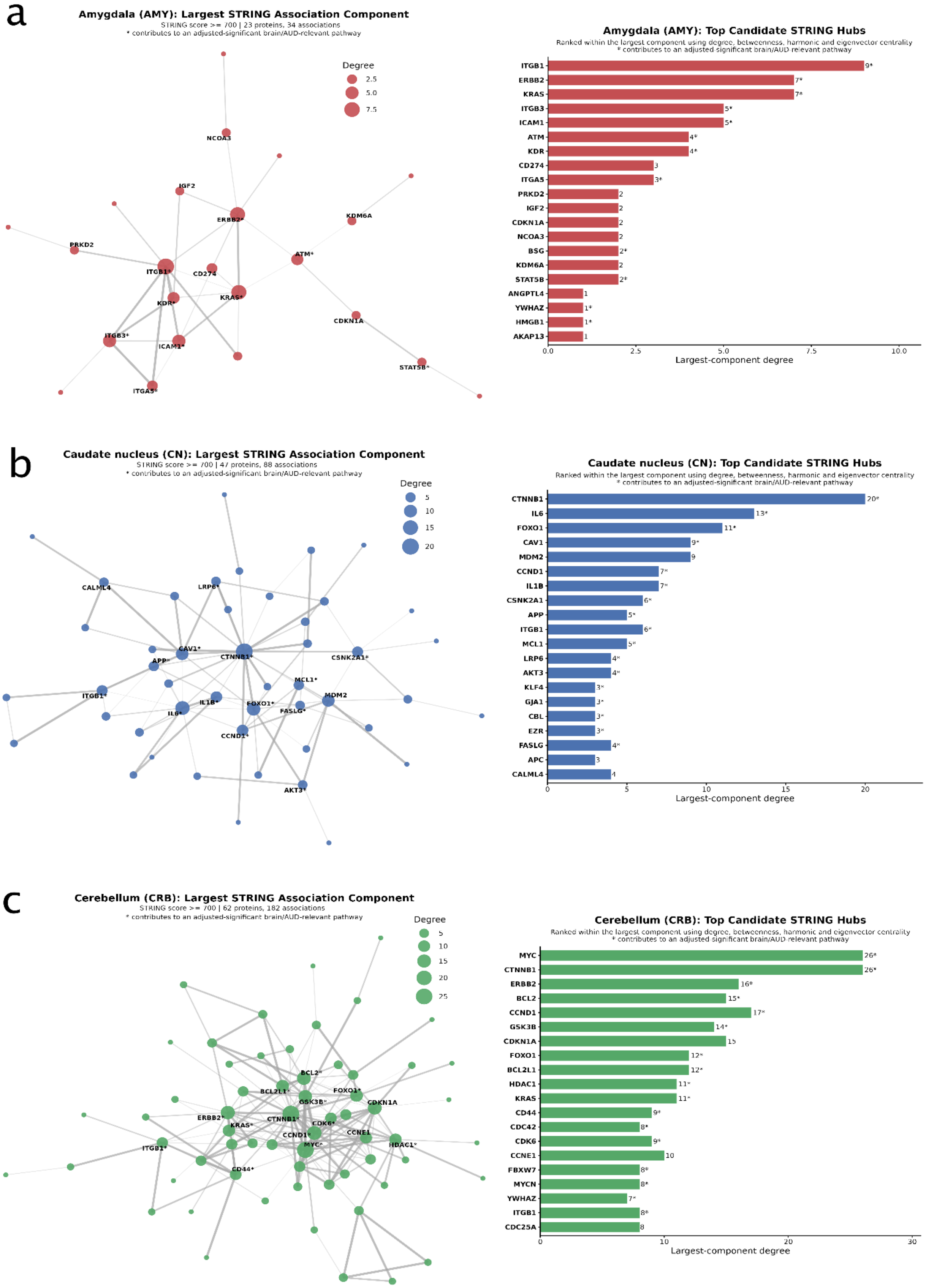

a
Amygdala (AMY): Largest STRING Association Component
STRING score >= 700 | 23 proteins, 34 associations
* contributes to an adjusted-significant brain/AUD-relevant pathway
Degree
2.5
5.0
7.5
NCOA3
IGF2
ERBB2*
KDM6A
PRKD2
ATM*
ITGB1*
CD274
KDR*
KRAS*
CDKN1A
ITGB3*
ICAM1*
STAT5B*
ITGA5*
Amygdala (AMY): Top Candidate STRING Hubs
Ranked within the largest component using degree, betweenness, harmonic and eigenvector centrality
* contributes to an adjusted-significant brain/AUD-relevant pathway
ITGB1 9*
ERBB2 7*
KRAS 7*
ITGB3 5*
ICAM1 5*
ATM 4*
KDR 4*
CD274 3
ITGA5 3*
PRKD2 2
IGF2 2
CDKN1A 2
NCOA3 2
BSG 2*
KDM6A 2
STAT5B 2*
ANGPTL4 1
YWHAZ 1*
HMGB1 1*
AKAP13 1
0.0 2.5 5.0 7.5 10.0
Largest-component degree
b
Caudate nucleus (CN): Largest STRING Association Component
STRING score >= 700 | 47 proteins, 88 associations
* contributes to an adjusted-significant brain/AUD-relevant pathway
Degree
5
10
15
20
CALML4
LRP6*
CAV1*
CTNNB1*
CSNK2A1*
APP*
MCL1*
ITGB1*
MDM2
IL1B*
FOXO1*
FASLG*
IL6*
CCND1*
AKT3*
Caudate nucleus (CN): Top Candidate STRING Hubs
Ranked within the largest component using degree, betweenness, harmonic and eigenvector centrality
* contributes to an adjusted-significant brain/AUD-relevant pathway
CTNNB1 20*
IL6 13*
FOXO1 11*
CAV1 9*
MDM2 9
CCND1 7*
IL1B 7*
CSNK2A1 6*
APP 5*
ITGB1 6*
MCL1 5*
LRP6 4*
AKT3 4*
KLF4 3*
GJA1 3*
CBL 3*
EZR 3*
FASLG 4*
APC 3
CALML4 4
0 5 10 15 20
Largest-component degree
c
Cerebellum (CRB): Largest STRING Association Component
STRING score >= 700 | 62 proteins, 182 associations
* contributes to an adjusted-significant brain/AUD-relevant pathway
Degree
5
10
15
20
25
BCL2*
BCL2L1*
FOXO1*
GSK3B*
CDKN1A
ERBB2*
CTNNB1*
KRAS*
CDK6*
CCND1*
CCNE1
ITGB1*
MYC*
HDAC1*
CD44*
Cerebellum (CRB): Top Candidate STRING Hubs
Ranked within the largest component using degree, betweenness, harmonic and eigenvector centrality
* contributes to an adjusted-significant brain/AUD-relevant pathway
MYC 26*
CTNNB1 26*
ERBB2 16*
BCL2 15*
CCND1 17*
GSK3B 14*
CDKN1A 15
FOXO1 12*
BCL2L1 12*
HDAC1 11*
KRAS 11*
CD44 9*
CDC42 8*
CDK6 9*
CCNE1 10
FBXW7 8*
MYCN 8*
YWHAZ 7*
ITGB1 8*
CDC25A 8
0 10 20 30
Largest-component degree

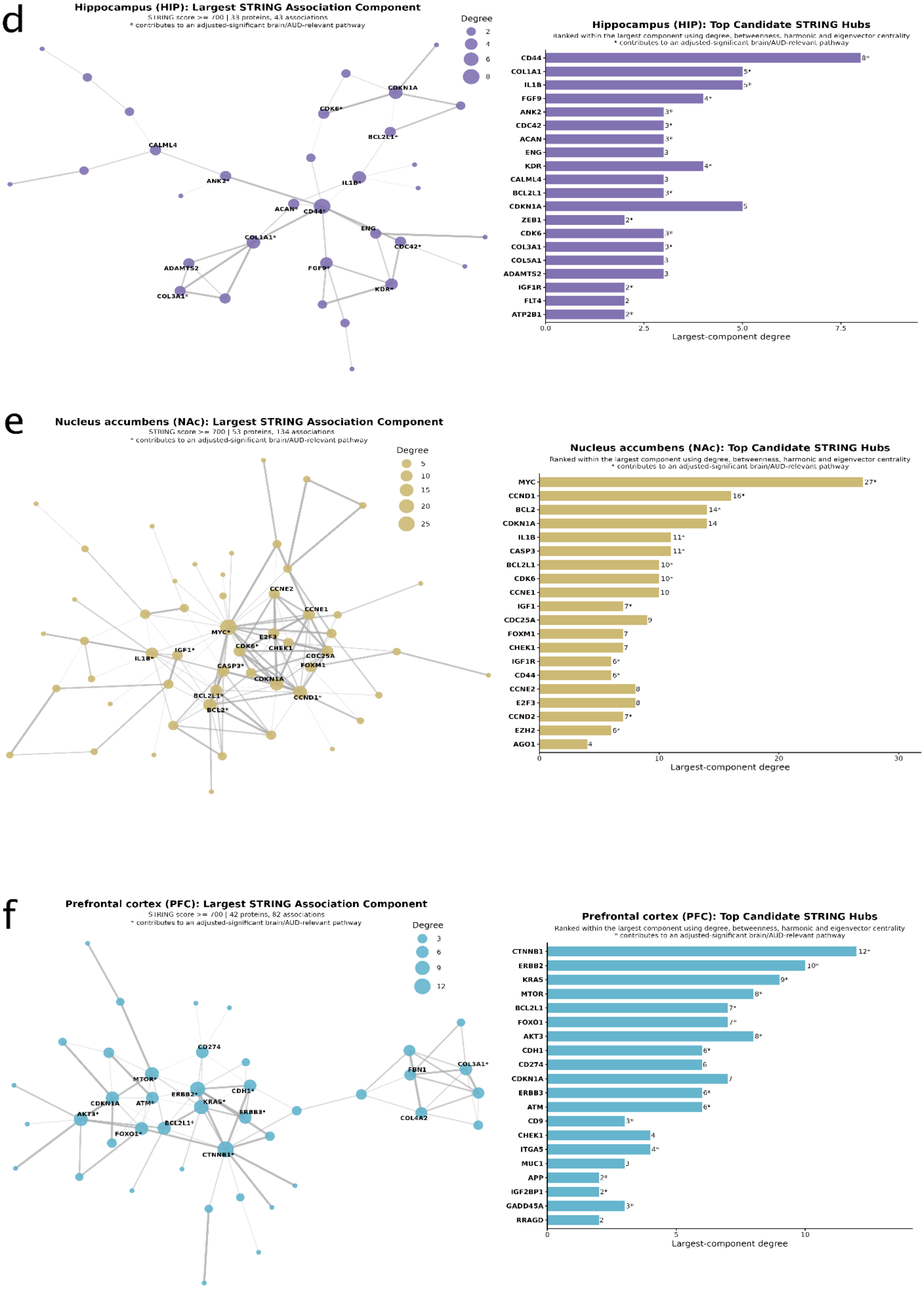

d
Hippocampus (HIP): Largest STRING Association Component
STRING score >= 700 | 33 proteins, 43 associations
* contributes to an adjusted-significant brain/AUD-relevant pathway
Degree
2
4
6
8
CDKN1A
CDK6*
BCL2L1*
CALML4
ANK2*
IL1B*
ACAN*
CD44*
ENG
COL1A1*
CDC42*
ADAMTS2
FGF9*
KDR*
COL3A1*
Hippocampus (HIP): Top Candidate STRING Hubs
Ranked within the largest component using degree, betweenness, harmonic and eigenvector centrality
* contributes to an adjusted-significant brain/AUD-relevant pathway
CD44 8*
COL1A1 5*
IL1B 5*
FGF9 4*
ANK2 3*
CDC42 3*
ACAN 3*
ENG 3
KDR 4*
CALML4 3
BCL2L1 3*
CDKN1A 5
ZEB1 2*
CDK6 3*
COL3A1 3*
COL5A1 3
ADAMTS2 3
IGF1R 2*
FLT4 2
ATP2B1 2*
0.0 2.5 5.0 7.5
Largest-component degree
e
Nucleus accumbens (NAc): Largest STRING Association Component
STRING score >= 700 | 53 proteins, 134 associations
* contributes to an adjusted-significant brain/AUD-relevant pathway
Degree
5
10
15
20
25
CCNE2
CCNE1
MYC*
E2F3
CDK6*
CHEK1
IGF1*
IL1B*
CDC25A
CASP3*
FOXM1
CDKN1A
BCL2L1*
CCND1*
BCL2*
Nucleus accumbens (NAc): Top Candidate STRING Hubs
Ranked within the largest component using degree, betweenness, harmonic and eigenvector centrality
* contributes to an adjusted-significant brain/AUD-relevant pathway
MYC 27*
CCND1 16*
BCL2 14*
CDKN1A 14
IL1B 11*
CASP3 11*
BCL2L1 10*
CDK6 10*
CCNE1 10
IGF1 7*
CDC25A 9
FOXM1 7
CHEK1 7
IGF1R 6*
CD44 6*
CCNE2 8
E2F3 8
CCND2 7*
EZH2 6*
AGO1 4
0 10 20 30
Largest-component degree
f
Prefrontal cortex (PFC): Largest STRING Association Component
STRING score >= 700 | 42 proteins, 82 associations
* contributes to an adjusted-significant brain/AUD-relevant pathway
Degree
3
6
9
12
CD274
MTOR*
ERBB2*
CDH1*
CDKN1A
ATM*
KRAS*
AKT3*
ERBB3*
BCL2L1*
FOXO1*
CTNNB1*
FBN1
COL3A1*
COL4A2
Prefrontal cortex (PFC): Top Candidate STRING Hubs
Ranked within the largest component using degree, betweenness, harmonic and eigenvector centrality
* contributes to an adjusted-significant brain/AUD-relevant pathway
CTNNB1 12*
ERBB2 10*
KRAS 9*
MTOR 8*
BCL2L1 7*
FOXO1 7*
AKT3 8*
CDH1 6*
CD274 6
CDKN1A 7
ERBB3 6*
ATM 6*
CD9 3*
CHEK1 4
ITGA5 4*
MUC1 3
APP 2*
IGF2BP1 2*
GADD45A 3*
RRAGD 2
0 5 10
Largest-component degree

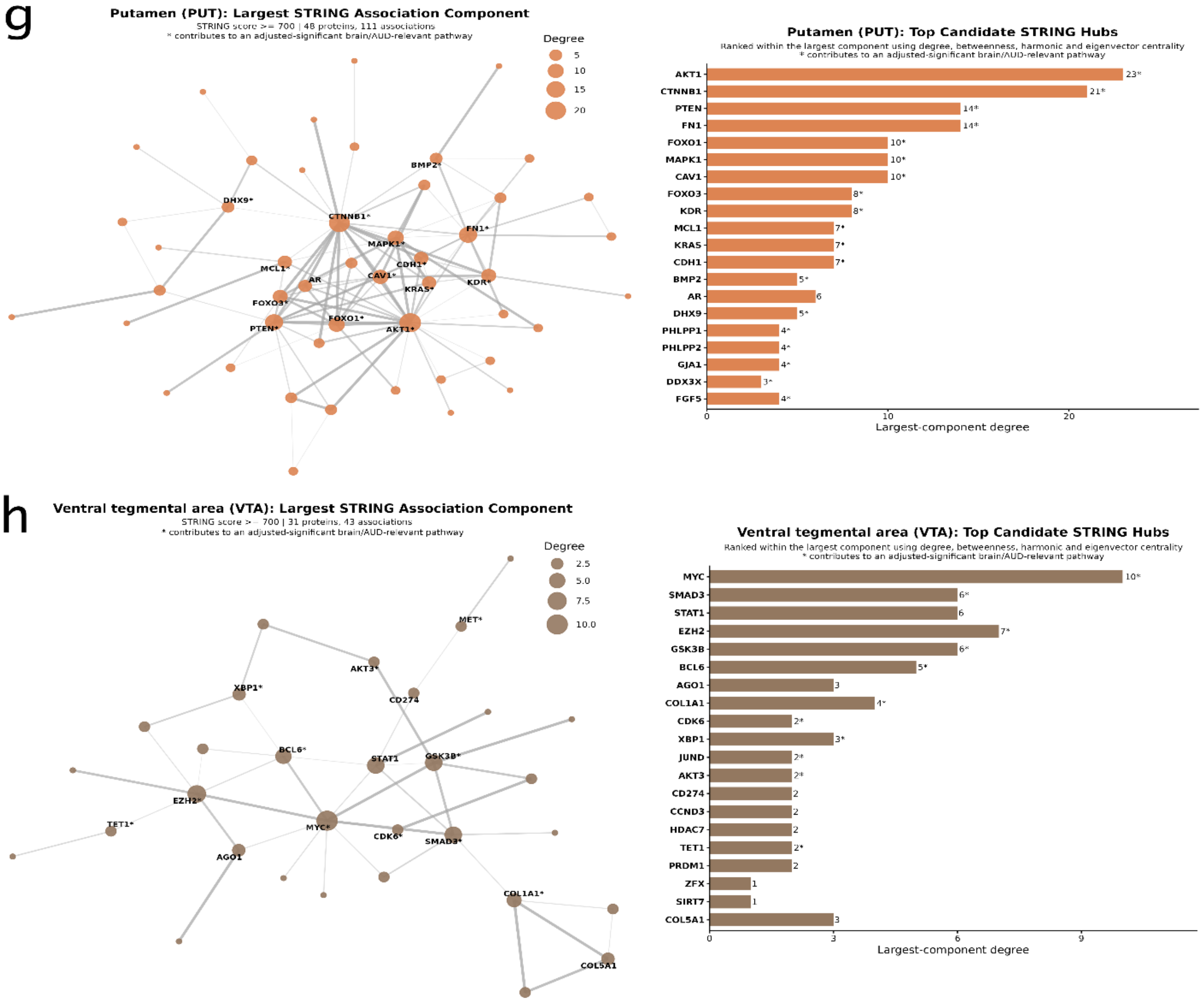

**Supplementary Fig. 2 | Protein-protein interaction (PPI) networks and candidate hub proteins across eight brain regions.**

Separate network plots are shown for each brain region: **a,** amygdala; **b,** caudate nucleus; **c,** cerebellum; **d,** hippocampus; **e,** nucleus accumbens; **f,** prefrontal cortex; **g,** putamen; and **h,** ventral tegmental area. Each plot on the left displays the largest connected component of the high-confidence STRING protein-association network generated from mRNA targets represented in the corresponding regional competing endogenous RNA (ceRNA) subnetwork. Each plot on the right displays the top candidate STRING hubs. The enlarged plots provide detailed views of node labels, connectivity, and region-specific network organization.

**Supplementary Table 1. Demographic details of brain tissue samples.**

| | Set 1 | | | Set 2 | | |
|---|---|---|---|---|---|---|
| | AUD Cases | Controls | *P*-value | AUD Cases | Controls | *P*-value |
| Daily Alcohol Use in grams (Mean ± SD) | 336.9 (± 405.6) | 7.8 (± 10.2) | 0.010 | 195 (± 104.2) | 9.1 (± 8.0) | 0.0002 |
| Sex | 6 (M), 6 (F) | 6 (M), 6 (F) | 1.000 | 8 (M), 0 (F) | 8 (M), 0 (F) | 1.000 |
| Age (Mean ± SD) | 49 (± 7) | 48 (± 8) | 0.911 | 54 (± 9) | 55 (± 8) | 0.727 |
| Postmortem interval in hours (Mean ± SD) | 37.1 (± 9.4) | 29.7 (± 12.6) | 0.116 | 38.6 (± 19.5) | 37.1 (± 14.9) | 0.865 |
| RNA integrity number (Mean ± SD) | AMY: 5.8 (± 1.2) | AMY: 6.1 (± 1.1) | 0.451 | AMY: 5.5 (± 1.3) | AMY: 5.8 (± 1.2) | 0.616 |
| | CN: 7.3 (± 0.8) | CN: 6.8 (± 1.9) | 0.453 | CN: 4.8 (± 1.5) | CN: 4.9 (± 1.7) | 0.881 |
| | CRB: 7.2 (± 1.1) | CRB: 7.3 (± 1.1) | 0.824 | CRB: 6.6 (± 1.3) | CRB: 7.2 (± 0.5) | 0.222 |
| | HIP: 6.2 (± 1.0) | HIP: 6.0 (± 1.6) | 0.790 | HIP: 6.4 (± 1.3) | HIP: 7.1 (± 0.5) | 0.167 |
| | NAc: 7.3 (± 1.0) | NAc: 6.5 (± 1.4) | 0.143 | NAc: N/A | NAc: N/A | N/A |
| | PFC: 6.8 (± 1.0) | PFC: 6.8 (± 1.6) | 0.940 | PFC: 5.3 (± 1.2) | PFC: 4.9 (± 1.3) | 0.467 |
| | PUT: 6.8 (± 1.0) | PUT: 7.0 (± 1.5) | 0.669 | PUT: 6.2 (± 1.2) | PUT: 6.5 (± 0.7) | 0.524 |
| | VTA: 6.1 (± 0.6) | VTA: 5.9 (± 1.1) | 0.603 | VTA: N/A | VTA: N/A | N/A |
| Brain weight in grams (mean ± SD) | 1348.1 (± 190.4) | 1416.7 (± 164.9) | 0.356 | 1453.4 (± 94.0) | 1505.5 (± 77.4) | 0.246 |
| Brain pH (mean ± SD) | 6.6 (± 0.2) | 6.6 (± 0.3) | 0.826 | 6.6 (± 0.2) | 6.7 (± 0.2) | 0.270 |
| Cerebral hemispheres | Left: 5; Right: 7 | Left: 9; Right: 3 | 0.214 | Left: 3; Right: 5 | Left: 5; Right: 3 | 0.619 |
| Smoking | Current: 10 | Current: 5 | 0.089 | Current: 5 | Current: 3 | 0.619 |
| | Never or former: 2 | Never or former: 7 | | Never or former: 3 | Never or former: 5 | |
| Liver disease | Yes: 9 | Yes: 6 | 0.400 | Yes: 6 | Yes: 7 | 1.000 |
| | No: 3 | No: 6 | | No: 2 | No: 1 | |

AUD: alcohol use disorder.

**P* values were calculated by t-tests for continuous variables and Fisher’s exact tests for categorical variables.

AMY: amygdala; CN: caudate nucleus; CRB: Cerebellum; HIP: hippocampus; NAc: nucleus accumbens; PFC: prefrontal cortex; PUT: putamen; and VTA: ventral tegmental area.

Liver disease: with (Yes) or without (No) steatosis or congestion.

**Supplementary Table 2. Top 15 differentially expressed circRNAs in each brain region.**

| Brain_Region | circRNA_ID | circRNA_Name | logFC | AveExpr | t | *P*.Value | Adj.*P*.Val | B | Direction |
|---|---|---|---|---|---|---|---|---|---|
| Amygdala | chr2:216141186-216162048 | circPOLHP1 | -1.73 | 6.39 | -3.97 | 1.9E-04 | 0.320 | -1.31 | Down |
| Amygdala | chr2:40428473-40430304 | circSLC8A1 | -2.95 | 9.63 | -3.95 | 2.0E-04 | 0.320 | 0.23 | Down |
| Amygdala | chr1:240868587-240936706 | circHNRNPA1P42 | -1.71 | 6.21 | -3.72 | 4.3E-04 | 0.457 | -1.77 | Down |
| Amygdala | chr13:46003139-46045516 | circZC3H13 | -1.46 | 6.92 | -3.54 | 7.6E-04 | 0.610 | -1.88 | Down |
| Amygdala | chr7:23185070-23187146 | circENSG00000285926 | -1.32 | 7.73 | -3.31 | 0.002 | 0.741 | -2.02 | Down |
| Amygdala | chr9:26346247-26569675 | circENSG00000309811 | 1.40 | 7.21 | 3.22 | 0.002 | 0.741 | -2.27 | Up |
| Amygdala | chr7:81970675-81982627 | circCACNA2D1 | -1.45 | 6.32 | -3.21 | 0.002 | 0.741 | -2.49 | Down |
| Amygdala | chr8:50530177-50536808 | circSNTG1 | 1.48 | 6.24 | 3.20 | 0.002 | 0.741 | -2.55 | Up |
| Amygdala | chr16:8915254-8917156 | circUSP7 | -1.51 | 6.67 | -3.16 | 0.002 | 0.741 | -2.53 | Down |
| Amygdala | chr15:51451645-51453641 | circDMXL2 | -1.46 | 6.52 | -3.08 | 0.003 | 0.741 | -2.63 | Down |
| Amygdala | chrX:53403566-53403893 | circSMC1A | -1.43 | 6.16 | -3.07 | 0.003 | 0.741 | -2.70 | Down |
| Amygdala | chr11:75879879-75912039 | circPPP1R1AP1 | -1.34 | 5.83 | -3.03 | 0.004 | 0.741 | -2.80 | Down |
| Amygdala | chr7:131429033-131445903 | circMKLN1 | 1.28 | 7.05 | 3.02 | 0.004 | 0.741 | -2.63 | Up |
| Amygdala | chr5:90781430-91102340 | circADGRV1 | 1.33 | 6.91 | 3.02 | 0.004 | 0.741 | -2.65 | Up |
| Amygdala | chr2:206866697-206881891 | circENSG00000229321 | -1.47 | 6.12 | -3.01 | 0.004 | 0.741 | -2.79 | Down |
| Caudate Nucleus | chr3:183276872-183318217 | circB3GNT5 | 2.08 | 5.88 | 4.49 | 1.5E-05 | 0.049 | 2.19 | Up |
| Caudate Nucleus | chr15:65700544-65701890 | circDENND4A | -1.81 | 6.17 | -4.02 | 9.4E-05 | 0.096 | 0.83 | Down |
| Caudate Nucleus | chr6:136151160-136155758 | circPDE7B_1 | -1.72 | 7.73 | -3.93 | 1.4E-04 | 0.096 | 0.80 | Down |
| Caudate Nucleus | chr11:7416042-7420635 | circSYT9 | 1.78 | 6.14 | 3.86 | 1.7E-04 | 0.096 | 0.34 | Up |
| Caudate Nucleus | chr6:146398769-146399699 | circGRM1 | -1.55 | 7.10 | -3.86 | 1.7E-04 | 0.096 | 0.50 | Down |
| Caudate Nucleus | chr12:111418119-111418877 | circSH2B3 | 1.80 | 5.72 | 3.78 | 2.3E-04 | 0.110 | 0.06 | Up |
| Caudate Nucleus | chr20:63775678-63790790 | circZBTB46 | 1.41 | 7.27 | 3.45 | 7.5E-04 | 0.274 | -0.69 | Up |
| Caudate Nucleus | chr9:19286769-19305527 | circDENND4C | 1.46 | 6.72 | 3.39 | 9.1E-04 | 0.285 | -0.89 | Up |
| Caudate Nucleus | chr1:203707009-203708104 | circATP2B4 | -1.49 | 6.27 | -3.38 | 9.5E-04 | 0.285 | -0.96 | Down |
| Caudate Nucleus | chr4:16585922-16759260 | circENSG00000248138 | -1.31 | 7.28 | -3.34 | 0.001 | 0.298 | -0.97 | Down |
| Caudate Nucleus | chr11:59658866-59659469 | circPATL1 | -1.46 | 6.62 | -3.23 | 0.002 | 0.369 | -1.33 | Down |
| Caudate Nucleus | chr10:68881958-68892773 | circSTOX1 | -1.48 | 5.68 | -3.19 | 0.002 | 0.385 | -1.45 | Down |
| Caudate Nucleus | chr20:24543020-24543577 | circSYNDIG1 | 1.46 | 5.98 | 3.17 | 0.002 | 0.385 | -1.49 | Up |
| Caudate Nucleus | chr4:76134175-76144473 | circNUP54 | 1.23 | 7.56 | 3.10 | 0.002 | 0.434 | -1.56 | Up |
| Caudate Nucleus | chr1:152332583-152341210 | circCCDST | 1.47 | 6.30 | 3.10 | 0.002 | 0.434 | -1.66 | Up |
| Cerebellum | chr18:74630967-74641122 | circDNAJC16 | 1.61 | 6.84 | 4.22 | 8.2E-05 | 0.134 | 0.50 | Up |
| Cerebellum | chr3:170122591-170126007 | circPHC3_6 | -1.81 | 5.68 | -4.16 | 1.0E-04 | 0.134 | 0.11 | Down |

**Supplementary Table 2 Continued**

| | | | | | | | | | |
|---|---|---|---|---|---|---|---|---|---|
| Cerebellum | chr6:156829227-156935576 | circARID1B_4 | 1.68 | 5.23 | 3.96 | 2.0E-04 | 0.175 | -0.44 | Up |
| Cerebellum | chr17:67891844-67894165 | circZNF407 | -1.61 | 5.43 | -3.41 | 0.001 | 0.507 | -1.52 | Down |
| Cerebellum | chr15:54235030-54265496 | circBPTF_5 | -1.45 | 6.37 | -3.26 | 0.002 | 0.548 | -1.70 | Down |
| Cerebellum | chr14:88416711-88433212 | circUNC13C_3 | -1.47 | 5.42 | -3.24 | 0.002 | 0.548 | -1.85 | Down |
| Cerebellum | chr4:109462901-109463644 | circSEC24B_1 | 1.38 | 5.60 | 3.15 | 0.002 | 0.566 | -2.00 | Up |
| Cerebellum | chr7:137521866-137609609 | circDGKI_2 | 1.44 | 5.20 | 3.11 | 0.003 | 0.566 | -2.12 | Up |
| Cerebellum | chr6:55514048-55542140 | circHMGCLL1_1 | -1.04 | 7.14 | -3.07 | 0.003 | 0.566 | -1.91 | Down |
| Cerebellum | chr10:115461941-115549536 | circSPATA7 | 1.38 | 5.31 | 3.06 | 0.003 | 0.566 | -2.19 | Up |
| Cerebellum | chr2:119877323-119900806 | circPTPN4_3 | -1.39 | 5.19 | -3.01 | 0.004 | 0.566 | -2.27 | Down |
| Cerebellum | chr1:15534237-15536814 | circATRNL1_20 | 1.41 | 5.80 | 3.00 | 0.004 | 0.566 | -2.27 | Up |
| Cerebellum | chrKN196480.1:47276-48154 | circUNMAPPED_chrKN196480 | 1.32 | 5.65 | 2.99 | 0.004 | 0.566 | -2.31 | Up |
| Cerebellum | chr3:186079817-186081175 | circETV5 | -1.33 | 5.74 | -2.98 | 0.004 | 0.566 | -2.32 | Down |
| Cerebellum | chr4:122927634-122979386 | circAFG2A | 1.17 | 6.59 | 2.96 | 0.004 | 0.566 | -2.23 | Up |
| Hippocampus | chr10:103570872-103585225 | circENSG00000287419 | 1.83 | 7.46 | 4.35 | 2.3E-05 | 0.068 | 0.89 | Up |
| Hippocampus | chr22:32931390-33006824 | circSYN3_1 | 1.67 | 6.75 | 3.71 | 2.8E-04 | 0.409 | -0.81 | Up |
| Hippocampus | chr9:96458379-96465778 | circHABP4_1 | -1.08 | 9.16 | -3.23 | 0.001 | 0.577 | -1.41 | Down |
| Hippocampus | chr17:44084555-44087696 | circHDAC5 | 1.42 | 7.00 | 3.23 | 0.001 | 0.577 | -1.78 | Up |
| Hippocampus | chr11:124117497-124119089 | circVWA5A | 1.40 | 7.09 | 3.20 | 0.002 | 0.577 | -1.85 | Up |
| Hippocampus | chr2:88782734-88792494 | circANKRD36BP2 | 1.32 | 7.64 | 3.20 | 0.002 | 0.577 | -1.76 | Up |
| Hippocampus | chr9:124908377-124912026 | circGOLGA1 | -1.44 | 6.21 | -3.10 | 0.002 | 0.577 | -2.13 | Down |
| Hippocampus | chr5:43161249-43161931 | circZNF131 | -1.38 | 6.98 | -3.09 | 0.002 | 0.577 | -2.08 | Down |
| Hippocampus | chr15:90441506-90443478 | circIQGAP1 | -1.38 | 6.63 | -3.08 | 0.002 | 0.577 | -2.12 | Down |
| Hippocampus | chr1:23071225-23072197 | circENSG00000240553 | -1.44 | 6.20 | -3.06 | 0.003 | 0.577 | -2.21 | Down |
| Hippocampus | chr8:53756555-53801896 | circATP6V1H_2 | 1.36 | 7.09 | 3.06 | 0.003 | 0.577 | -2.14 | Up |
| Hippocampus | chr10:126970702-126990603 | circDOCK1 | -1.33 | 7.33 | -3.05 | 0.003 | 0.577 | -2.13 | Down |
| Hippocampus | chr3:125560379-125582978 | circOSBPL11 | 1.31 | 7.20 | 3.04 | 0.003 | 0.577 | -2.16 | Up |
| Hippocampus | chr9:35295696-35313989 | circUNC13B | -1.31 | 7.22 | -2.98 | 0.003 | 0.621 | -2.25 | Down |
| Hippocampus | chr1:20941491-20981227 | circEIF4G3_1 | 1.27 | 7.14 | 2.94 | 0.004 | 0.621 | -2.35 | Up |
| Nucleus Accumbens | chr14:67023633-67122377 | circENSG00000307479 | 1.82 | 6.39 | 4.02 | 1.6E-04 | 0.514 | -3.11 | Up |
| Nucleus Accumbens | chr16:23988508-24035547 | circPRKCB | 1.77 | 7.23 | 3.73 | 4.1E-04 | 0.514 | -3.13 | Up |
| Nucleus Accumbens | chr6:17539269-17543143 | circCAP2_1 | -1.80 | 6.14 | -3.69 | 4.7E-04 | 0.514 | -3.38 | Down |
| Nucleus Accumbens | chr8:105419144-105561481 | circZFPM2 | -1.55 | 6.37 | -3.48 | 9.2E-04 | 0.662 | -3.49 | Down |

**Supplementary Table 2 Continued**

| | | | | | | | | | |
|---|---|---|---|---|---|---|---|---|---|
| Nucleus Accumbens | chr12:112502144-112506422 | circPTPN11 | -1.74 | 6.92 | -3.45 | 0.001 | 0.662 | -3.39 | Down |
| Nucleus Accumbens | chr6:136151160-136155758 | circPDE7B_1 | -1.93 | 7.83 | -3.23 | 0.002 | 0.999 | -3.26 | Down |
| Nucleus Accumbens | chr2:99412731-99435941 | circREV1_2 | -1.41 | 6.76 | -3.15 | 0.003 | 0.999 | -3.59 | Down |
| Nucleus Accumbens | chr1:21272699-21290156 | circECE1 | 1.51 | 6.48 | 3.14 | 0.003 | 0.999 | -3.64 | Up |
| Nucleus Accumbens | chr16:87975048-87984259 | circBANP | 1.39 | 7.01 | 3.08 | 0.003 | 0.999 | -3.62 | Up |
| Nucleus Accumbens | chr1:35474805-35479212 | circKIAA0319L_2 | -1.50 | 6.59 | -3.06 | 0.003 | 0.999 | -3.69 | Down |
| Nucleus Accumbens | chr8:68038159-68060779 | circPREX2_1 | 1.48 | 6.55 | 2.98 | 0.004 | 0.999 | -3.75 | Up |
| Nucleus Accumbens | chr10:24629996-24635103 | circARHGAP21_1 | -1.29 | 6.80 | -2.92 | 0.005 | 0.999 | -3.71 | Down |
| Nucleus Accumbens | chr12:27714780-27737608 | circMRPS35 | 1.35 | 7.12 | 2.88 | 0.005 | 0.999 | -3.74 | Up |
| Nucleus Accumbens | chr11:103303093-103436032 | circDYNC2H1 | -1.46 | 6.15 | -2.85 | 0.006 | 0.999 | -3.85 | Down |
| Nucleus Accumbens | chrX:150592605-150619139 | circMTM1 | -1.18 | 7.22 | -2.85 | 0.006 | 0.999 | -3.73 | Down |
| Prefrontal Cortex | chr5:88282042-88292643 | circTMEM161B_DT | -1.74 | 7.88 | -4.28 | 3.3E-05 | 0.054 | 1.85 | Down |
| Prefrontal Cortex | chr12:94375886-94403262 | circCEP83 | 1.76 | 6.05 | 3.90 | 1.5E-04 | 0.135 | 0.43 | Up |
| Prefrontal Cortex | chr6:161034259-161049979 | circMAP3K4 | 1.42 | 7.73 | 3.86 | 1.7E-04 | 0.135 | 0.53 | Up |
| Prefrontal Cortex | chr13:77744283-77753358 | circSLAIN1 | -1.62 | 6.94 | -3.69 | 3.1E-04 | 0.169 | -0.08 | Down |
| Prefrontal Cortex | chr3:197136542-197149796 | circDLG1 | -1.62 | 6.53 | -3.69 | 3.2E-04 | 0.169 | -0.11 | Down |
| Prefrontal Cortex | chr17:59070823-59084089 | circTRIM37 | 1.46 | 6.53 | 3.44 | 7.6E-04 | 0.305 | -0.78 | Up |
| Prefrontal Cortex | chr3:3777725-3789074 | circSUMF1 | 1.34 | 7.28 | 3.39 | 9.1E-04 | 0.323 | -0.86 | Up |
| Prefrontal Cortex | chr5:124639133-124701269 | circZNF608_1 | 1.40 | 7.39 | 3.36 | 0.001 | 0.323 | -0.95 | Up |
| Prefrontal Cortex | chr5:90781430-91102340 | circADGRV1 | 1.38 | 6.65 | 3.27 | 0.001 | 0.361 | -1.18 | Up |
| Prefrontal Cortex | chr7:78343778-78369213 | circMAGI2_1 | 1.41 | 6.13 | 3.24 | 0.002 | 0.361 | -1.32 | Up |
| Prefrontal Cortex | chr7:22960256-22991139 | circHYCC1_2 | -1.26 | 7.43 | -3.21 | 0.002 | 0.361 | -1.31 | Down |
| Prefrontal Cortex | chr4:143437999-143440382 | circGAB1_1 | -1.43 | 6.39 | -3.18 | 0.002 | 0.361 | -1.45 | Down |
| Prefrontal Cortex | chr2:58048827-58089723 | circVRK2 | -1.39 | 7.05 | -3.17 | 0.002 | 0.361 | -1.43 | Down |
| Prefrontal Cortex | chr7:81968887-81982627 | circCACNA2D1_1 | -1.32 | 7.09 | -3.17 | 0.002 | 0.361 | -1.43 | Down |
| Prefrontal Cortex | chr1:237423092-237469187 | circRYR2_2 | 1.40 | 6.49 | 3.14 | 0.002 | 0.361 | -1.53 | Up |
| Putamen | chr9:111386377-111391824 | circECPAS_1 | -1.04 | 9.17 | -4.65 | 2.1E-05 | 0.048 | 2.66 | Down |
| Putamen | chr2:40428473-40430304 | circSLC8A1 | -3.49 | 7.59 | -4.54 | 3.0E-05 | 0.048 | 2.09 | Down |
| Putamen | chr1:70076077-70107826 | circLRRC7_2 | 1.74 | 6.61 | 4.32 | 6.5E-05 | 0.069 | 1.08 | Up |
| Putamen | chr12:82369387-82403130 | circMETTL25 | -1.56 | 5.48 | -3.64 | 6.0E-04 | 0.322 | -0.73 | Down |
| Putamen | chr11:116927219-116957064 | circSIK3 | -1.61 | 6.52 | -3.58 | 7.3E-04 | 0.332 | -0.75 | Down |
| Putamen | chr5:76300729-76301545 | circSV2C | 1.60 | 6.02 | 3.44 | 0.001 | 0.332 | -1.11 | Up |

**Supplementary Table 2 Continued**

| | | | | | | | | | |
|---|---|---|---|---|---|---|---|---|---|
| Putamen | chr2:58221942-58232112 | circFANCL_1 | -1.07 | 7.66 | -3.40 | 0.001 | 0.332 | -0.98 | Down |
| Putamen | chr10:30026103-30029866 | circENSG00000304527 | 1.66 | 5.72 | 3.38 | 0.001 | 0.332 | -1.28 | Up |
| Putamen | chr2:112299849-112300029 | circZC3H6_1 | -1.13 | 7.65 | -3.37 | 0.001 | 0.332 | -1.08 | Down |
| Putamen | chr2:140700250-140716816 | circLRP1B_4 | 1.48 | 5.38 | 3.33 | 0.002 | 0.332 | -1.41 | Up |
| Putamen | chr1:233198939-233208689 | circENSG00000298828_6 | -1.55 | 5.59 | -3.33 | 0.002 | 0.332 | -1.40 | Down |
| Putamen | chr9:123070350-123076762 | circRABGAP1_3 | 1.51 | 6.01 | 3.32 | 0.002 | 0.332 | -1.37 | Up |
| Putamen | chr5:11346372-11397203 | circCTNND2 | 1.53 | 6.22 | 3.28 | 0.002 | 0.332 | -1.45 | Up |
| Putamen | chr11:129161605-129164427 | circARHGAP32 | -1.47 | 5.82 | -3.24 | 0.002 | 0.332 | -1.55 | Down |
| Putamen | chr14:49709159-49743805 | circKLHDC1 | -1.13 | 7.29 | -3.23 | 0.002 | 0.332 | -1.43 | Down |
| Ventral Tegmental Area | chr14:39158285-39159550 | circTRAPPC6B | -1.98 | 6.67 | -4.49 | 1.6E-05 | 0.045 | 1.34 | Down |
| Ventral Tegmental Area | chr13:41865736-41887361 | circVWA8_4 | -1.90 | 6.67 | -4.25 | 4.0E-05 | 0.058 | 0.70 | Down |
| Ventral Tegmental Area | chr9:16727797-16738485 | circBNC2 | -1.76 | 6.97 | -3.80 | 2.2E-04 | 0.217 | -0.41 | Down |
| Ventral Tegmental Area | chr17:66496201-66514466 | circPRKCA | -1.58 | 6.34 | -3.54 | 5.5E-04 | 0.391 | -1.06 | Down |
| Ventral Tegmental Area | chr16:53844155-53888951 | circFTO | -1.58 | 7.16 | -3.49 | 6.7E-04 | 0.391 | -1.10 | Down |
| Ventral Tegmental Area | chrKV880768.1:973309-973833 | circUNMAPPED_chrKV880768 | -1.41 | 7.12 | -3.34 | 0.001 | 0.540 | -1.39 | Down |
| Ventral Tegmental Area | chr6:39578056-39613318 | circKIF6 | 1.27 | 7.78 | 3.28 | 0.001 | 0.563 | -1.43 | Up |
| Ventral Tegmental Area | chr12:31451940-31495919 | circDENND5B | -1.50 | 6.41 | -3.23 | 0.002 | 0.567 | -1.72 | Down |
| Ventral Tegmental Area | chr8:104041326-104148848 | circENSG00000297659_1 | -1.32 | 7.56 | -3.16 | 0.002 | 0.635 | -1.75 | Down |
| Ventral Tegmental Area | chr15:98707562-98708107 | circIGF1R | 1.39 | 6.78 | 3.11 | 0.002 | 0.663 | -1.93 | Up |
| Ventral Tegmental Area | chr4:118105018-118143684 | circENSG00000297398_2 | -1.10 | 8.23 | -3.08 | 0.003 | 0.666 | -1.76 | Down |
| Ventral Tegmental Area | chr5:137634037-137639977 | circKLHL3 | -1.29 | 7.06 | -2.99 | 0.003 | 0.675 | -2.14 | Down |
| Ventral Tegmental Area | chr19:23373742-23374764 | circZNF91 | -1.34 | 6.82 | -2.98 | 0.003 | 0.675 | -2.19 | Down |
| Ventral Tegmental Area | chr9:35295696-35313989 | circUNC13B | 1.21 | 7.54 | 2.96 | 0.004 | 0.675 | -2.16 | Up |
| Ventral Tegmental Area | chr7:23185070-23187146 | circENSG00000285926 | -1.10 | 7.90 | -2.95 | 0.004 | 0.675 | -2.08 | Down |

$\log_2$FC: the $\log_2$ fold-change (FC) between cases and controls.
AveExpr: average circRNA expression level.
t: the t-statistic used to assess differential expression.
*P*.Value: the *P*-value for differential expression (this value is not adjusted for multiple testing).
adj.*P*.Val: the *P*-value adjusted for multiple testing (the default is Benjamini-Hochberg procedure).
B: the empirical Bayes log odds of differential expression.

**Supplementary Table 3. Functional enrichment of circRNA host genes.**

| Brain_Region | KEGG_Pathway | NES | *P*.Value | Adj.*P*.Val | Size |
|---|---|---|---|---|---|
| Amygdala | Lysine Degradation | 2.140 | 0.000 | 0.016 | 10 |
| Amygdala | PRC2.2 Activation By H2ak119 Ubiquitination | -1.875 | 0.001 | 0.038 | 6 |
| Amygdala | Endocytosis | -1.561 | 0.025 | 0.297 | 28 |
| Amygdala | Adherens Junction | -1.552 | 0.045 | 0.465 | 14 |
| Caudate Nucleus | Toll-like Receptor Signaling | 1.641 | 0.020 | 0.917 | 12 |
| Caudate Nucleus | Glycerolipid Metabolism | 1.654 | 0.024 | 0.917 | 9 |
| Caudate Nucleus | Neurotrophin Signaling | 1.526 | 0.048 | 0.917 | 30 |
| Cerebellum | Parkinson's Disease | -1.677 | 0.027 | 0.766 | 7 |
| Cerebellum | Nucleotide Excision Repair | -1.662 | 0.030 | 0.766 | 5 |
| Cerebellum | Oxidative Phosphorylation | -1.638 | 0.033 | 0.766 | 8 |
| Hippocampus | NOD-like Receptor Signaling | -1.858 | 0.002 | 0.204 | 5 |
| Hippocampus | GF-RTK-PI3K Signaling | 1.635 | 0.013 | 0.102 | 7 |
| Hippocampus | Lysine Degradation | 1.681 | 0.019 | 0.419 | 9 |
| Hippocampus | JAK-STAT Signaling | 1.590 | 0.033 | 0.458 | 11 |
| Hippocampus | GF-RTK-RAS-PI3K Signaling | 1.597 | 0.038 | 0.185 | 8 |
| Nucleus Accumbens | GF-RTK-RAS-ERK Signaling | 1.746 | 0.008 | 0.116 | 8 |
| Nucleus Accumbens | Calcium Signaling | 1.712 | 0.009 | 0.407 | 25 |
| Nucleus Accumbens | Long-term Potentiation | 1.672 | 0.014 | 0.407 | 17 |
| Nucleus Accumbens | GF-RTK-PI3K Signaling | 1.673 | 0.016 | 0.150 | 8 |
| Nucleus Accumbens | Long-term Depression | 1.687 | 0.025 | 0.520 | 13 |
| Nucleus Accumbens | GF-RTK-RAS-PI3K Signaling | 1.555 | 0.043 | 0.242 | 9 |
| Nucleus Accumbens | ErbB Signaling | 1.501 | 0.047 | 0.583 | 24 |
| Prefrontal Cortex | Gene Silencing by H3K27 methylation and H2AK119ub1 ubiquitination | 1.567 | 0.037 | 0.534 | 8 |
| Putamen | Oxidative Phosphorylation | -1.549 | 0.047 | 0.797 | 8 |
| Ventral Tegmental Area | Long-term Potentiation | -1.952 | 0.001 | 0.039 | 15 |
| Ventral Tegmental Area | Calcium Signaling | -1.893 | 0.003 | 0.065 | 21 |
| Ventral Tegmental Area | GF-RTK-RAS-ERK Signaling | 1.696 | 0.015 | 0.074 | 8 |

**Supplementary Table 3 Continued**

| | | | | | |
|---|---|---|---|---|---|
| Ventral Tegmental Area | GF-RTK-RAS-PI3K Signaling | 1.695 | 0.015 | 0.074 | 8 |
| Ventral Tegmental Area | GnRH Signaling | -1.736 | 0.017 | 0.194 | 16 |
| Ventral Tegmental Area | Cohesin Loading | 1.651 | 0.017 | 0.074 | 5 |
| Ventral Tegmental Area | GF-RTK-PI3K Signaling | 1.703 | 0.020 | 0.074 | 7 |
| Ventral Tegmental Area | Parkinson's Disease | -1.624 | 0.020 | 0.194 | 7 |
| Ventral Tegmental Area | WNT Signaling | -1.627 | 0.030 | 0.198 | 17 |
| Ventral Tegmental Area | CRHR-PKA-ACTH Signaling | -1.601 | 0.031 | 0.074 | 5 |
| Ventral Tegmental Area | GHRHR-PKA-GH Signaling | -1.601 | 0.031 | 0.074 | 5 |
| Ventral Tegmental Area | TSH-Tg Signaling | -1.601 | 0.031 | 0.074 | 5 |
| Ventral Tegmental Area | Adherens Junction | 1.600 | 0.031 | 0.198 | 13 |
| Ventral Tegmental Area | VGCC Ca2 Apoptotic | -1.588 | 0.036 | 0.080 | 5 |
| Ventral Tegmental Area | Hedgehog Signaling | -1.471 | 0.049 | 0.236 | 5 |

NES: Normalized enrichment score.
*P*.Value (nominal *P* value): The unadjusted significance of enrichment for an individual pathway.
Adj.*P*.Val (Adjusted *P* value): The *P* value corrected for testing multiple pathways.
Size: the number of pathway genes that overlap with the genes in the ranked list.
